# Geometric content of visual form representations across development

**DOI:** 10.64898/2026.12.07.771867

**Authors:** Léa Paty, Penelope Maran, Judith Vergne, Théo Morfoisse, Lucie Martin, Ana Durón Tejedor, Viviane Huet, Maxine Dos Santos, Véronique Izard

## Abstract

The idea that geometry derives from humans’ representations of space has a long history in philosophy and psychology. Accordingly, children start responding to geometric features in their environment much before they receive any relevant instruction. In detail, however, the content of children’s geometric abilities, and thus the status of these abilities as a foundation for human geometric knowledge, remains unclear. To characterize geometric content, here we use Klein’s Erlangen program, a framework bringing together major mathematical theories of geometry and ordering them from least to most abstract. We tested children and adults from a large interval of ages on perception and categorization tasks, with visual form stimuli displaying geometric variations targeting each geometry in Klein’s framework. Our results indicate that preschool age children encode properties from all the geometries in Klein’s framework, and use all these geometries to categorize forms by their “shape”. Later, while children’s and adolescents’ perception of geometric properties remains stable, their conception of “shape” changes dramatically, to eventually converge on one specific geometry: Unscaled Euclidean geometry, which characterizes figures by their metric proportions, ignoring variations in position, orientation and size. While Unscaled Euclidean geometry may be humans’ preferred geometry at the end of development, young children thus possess rich intuitions for geometry spanning several levels of abstraction, on which school geometry can build.

**Significance Statement:** While children start responding to geometric features in their environment at an early age, little is known about the content of these geometric abilities and their development. We tested participants from a large interval of ages on perception and categorization tasks with visual forms, while manipulating low-level (e.g. orientation) to highly abstract (e.g. number of peaks) geometric features. Children of all ages, including preschoolers, encoded features from all levels of geometric abstraction. Nevertheless, children’s use of geometric features to categorize forms by “shape” changed dramatically between preschool and adolescence. Together, these findings indicate that children come to school with a rich repertoire of geometric representations, but analyze shapes in ways fundamentally different from adults.

## Introduction

From infancy on, children can perceive numerical quantities (1, 2), responding preferentially to number over and above other non-numerical features of displays (3, 4). This “number sense” is found across cultures, including in cultures speaking languages with few number words (5, 6). It supports children’s learning of school arithmetic (7, 8), and more generally has been proposed to enable humans’ numerical cognition (9–11).

Similarly, the idea that geometry finds its roots in representations of the world has a long history in philosophy and psychology (12–14), and found empirical support in the cognitive science literature (9, 15–18). For instance, from an early age, children and adults can use geometric cues to identify deviants in arrays of visual or tactile forms, even in the absence of formal instruction in geometry (19–28). Just like in the case of number, such core geometric intuitions are shared across cultures, even for cultures lexicalizing markedly different spatial properties (19, 22, 25, 27), and they correlate with school learning of geometry (29).

While these findings establish the existence of core geometric intuitions, however, they only provide limited information about the content of those intuitions. It should be noted that assessing geometric intuitions raises particular difficulties, because geometry rests on a multitude of primitive concepts (Point, Line, Length, Angle, Parallelism, Intersection, Inside/Outside …), which each may or may not be supported by core intuitions. As a first approach to solve this practical challenge, some authors resorted to general tests covering a whole variety of geometric concepts (23, 25–27). These tests are well suited to establish the existence of geometric abilities in general, however they only devote one or a few trials to each geometric concept, limiting the robustness of conclusions at the concept level. Other studies, in contrast, targeted specific geometric properties using carefully controlled stimuli in repeated trials (size and shape: 22; symmetry: 24; parallelism: 30; forms and patterns regularity: 19, 20, 31, 32; lines and nodes configurations or “network topology”: 21). These focused studies provide evidence for an early sensitivity to a range of geometric properties; still, to this date they only cover a sparse subset of all possible geometric concepts.

To circumvent the practical difficulties in surveying long lists of geometric concepts, here we rely on Klein’s Erlangen program (33–38), a mathematical framework bringing together several theories of geometry and ordering them from least to most abstract (Identity geometry, Scaled Euclidean geometry, Unscaled Euclidean geometry, Affine geometry, Projective geometry and Topology; Figure 1). These geometries can be seen as different vocabularies encoding some properties of space and figures, while abstracting away other properties. More specifically, Klein’s framework uses geometric transformations to characterize geometries: the properties encoded by a given geometry are those that are preserved by its associated type of transformation, and conversely, the properties abstracted away are those that are altered by these transformations. To illustrate this logic, consider similitudes, one type of geometric transformations from Klein’s framework. Similitudes alter figures’ size, orientation and position while preserving other properties, such as angles and length ratios. As a result, figures differing only in size, position and orientation are equivalent according to the geometry associated with similitudes: Unscaled Euclidean geometry. Klein’s framework applies the same process to a list of nested and increasingly stronger geometric transformations (Figure 1A), and thus defines geometries that are progressively more and more abstract, in the sense that they filter out more and more details about figures (Figure 1B). Importantly, every geometric property can be given a level of geometric abstraction in this framework: the level of the most abstract geometry encoding this property (Figure 1C). Klein’s framework thus carves the untractable list of all possible geometric concepts into a tractable small number of levels of geometric abstraction, making it a perfect tool to probe the geometric content of humans’ intuitions.

**Figure 1.**
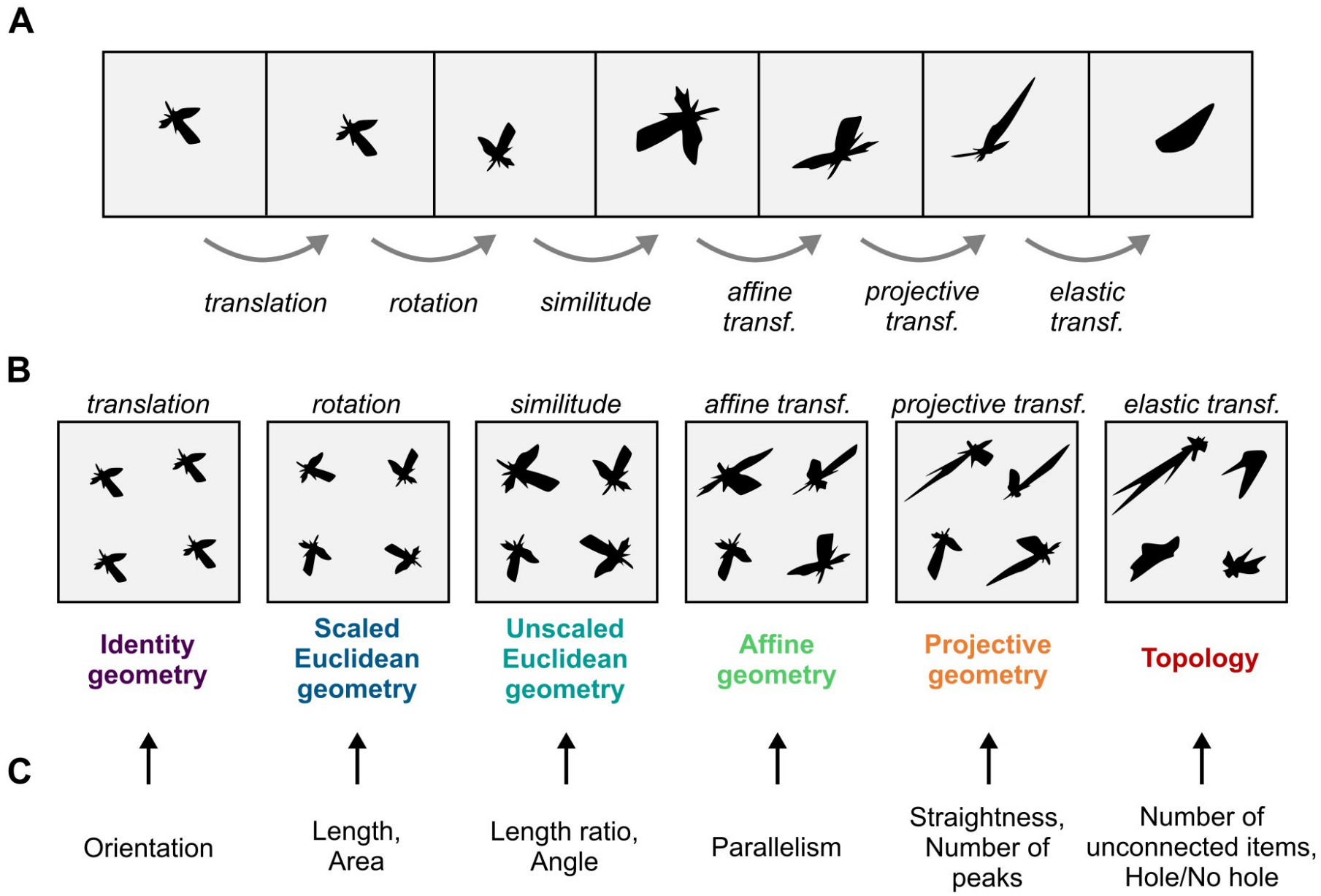
Klein’s framework. (A) Nested and increasingly stronger geometric transformations characterizing Klein’s geometries: translation (altering position only), rotation (adding orientation changes on top of position changes), similitude (adding changes in size), affine transformation (adding homogeneous stretch and/or skew along one direction), projective transformation (adding projective stretch, which is non-homogeneous), elastic transformation (transforming the figure in any elastic way, as long as it does not rip it up). (B) The geometries in Klein’s framework. Each type of transformation presented in panel A characterizes a mathematical theory of geometry: the four figures of each box are related by the same type of transformation (named above the box in black and italic font) and are all equivalent by the corresponding geometry (named below the box in colored and bold font). Generally, each geometry encodes figures in terms of the geometric properties preserved by the associated type of geometric transformation but abstracts away properties that are altered by transformations of this type. Geometries situated on the right are more and more abstract: they filter away increasingly many details about the figure. (C) Every geometric property can be attributed a level of geometric abstraction in Klein’s framework: the level of the most abstract geometry encoding this property. To illustrate this idea, the figure lists example properties belonging to each level of geometric abstraction.

Empirical findings suggest that adults and children are able to encode geometric properties from all the levels of geometric abstraction of Klein’s framework, starting from an early age. More specifically, children and adults are sensitive to properties like orientation (Identity level; 39, 40), size (Scaled Euclidean level; 22, 41, 42), angle and aspect ratio (Unscaled Euclidean level; 22, 43, 44), as well as more abstract properties like parallelism (Affine level; 30, 43), straightness (Projective level; 45, 46), and the presence of holes (Topology; 21, 34, 47). Past studies however have tended to focus on one or few geometric properties, using different age ranges, paradigms and stimuli, such that the literature only provides snapshots of the geometric content of visual representations over the course of development. In addition, and most importantly, these studies often do not clearly establish which level of geometric abstraction drives participants’ answers. For instance, one study (46) established that children are able to detect figures with straight sides (a projective-level property) amongst curved figures that were exactly identical; and performance in this condition was compared to another condition, where the target figure differed from the standard figures in amount of curvature (a less abstract unscaled Euclidean-level property). Better performance at detecting projective- than unscaled Euclidean-level variations suggests that children may have encoded affine- or projective-level properties. However, it is also possible that participants relied on properties from lower levels of abstraction in both conditions, since in both cases the target form had to be found amongst distractors that were all strictly identical. To clearly establish that responses are driven by the projective level of abstraction, for instance, one should prove that participants can detect projective-level variations amongst figures displaying the full range of variations abstracted away in Projective geometry. Very few of the studies targeting properties from Klein’s higher levels of abstraction have implemented these necessary controls, to the point that, to our knowledge, there is currently no clear evidence that children encode projective-level properties at any age. In response to these limitations, our study was undertaken to examine whether children and adults encode geometric properties from each of Klein’s levels of geometric abstraction over a long developmental period, from preschool age to adulthood.

We also wished to address a second gap in the literature. As reviewed above, past studies have typically assessed children and adults’ ability to detect variations in the geometric properties of visual forms, but mere detection tasks provide only partial information on the potential of form representations as foundations for geometric knowledge. For example, imagine forms varying only in orientation, such as those presented on figure 1B. You may find these orientation differences easy to detect, but still consider that the figures presented are essentially the same. More generally, people may possess strong intuitions identifying which differences truly matter in visual forms. Characterizing these intuitions is indispensable to analyzing the role of form representations in the development of human geometric knowledge, as it is unlikely that properties judged unimportant will be spontaneously harnessed in geometry learning.

In summary, the present study aims to provide a comprehensive picture of the geometric content of visual form representations in children and adults. We tested participants over a wide range of ages, using 2-dimensional visual figures manipulated to present variations at all levels of abstraction in Klein’s framework. In a first experiment, we used a deviant detection task and tested whether children and adults encode properties at each level of geometric abstraction. In the next two experiments, we used a same/different task to probe participants’ concept of “shape” and assess which levels of geometric abstraction are associated with true differences in shape.

## Results

### Visual form representations encode properties from various levels of geometric abstraction

In our first experiment, we asked children and adult participants to identify a deviant form amongst visual forms (Figure 2A). Each condition targeted a different level of abstraction from Klein’s framework. For instance, in the Unscaled Euclidean condition we presented three standard forms related by similitudes (the type of transformation abstracted away in Unscaled Euclidean geometry) and an intruder form that had been stretched and skewed by an affine transformation (one step stronger than similitudes). Analyzing such displays in terms of Unscaled Euclidean-level properties identifies a deviant: by definition, the three standard forms are equivalent in terms of their Unscaled Euclidean properties, but the deviant form is not. In contrast, using properties from Klein’s higher levels of abstraction would not identify a deviant, as all the forms are equivalent according to these more abstract properties. In reverse, using less abstract properties would make all the forms appear different from each other, without identifying a deviant standing out amongst standard forms. By contrasting successive transformations from Klein’s framework, our task thus assessed whether participants encoded geometric properties belonging to the five first levels of geometric abstraction in Klein’s framework: Identity, Scaled Euclidean, Unscaled Euclidean, Affine and Projective.

**Figure 2.**
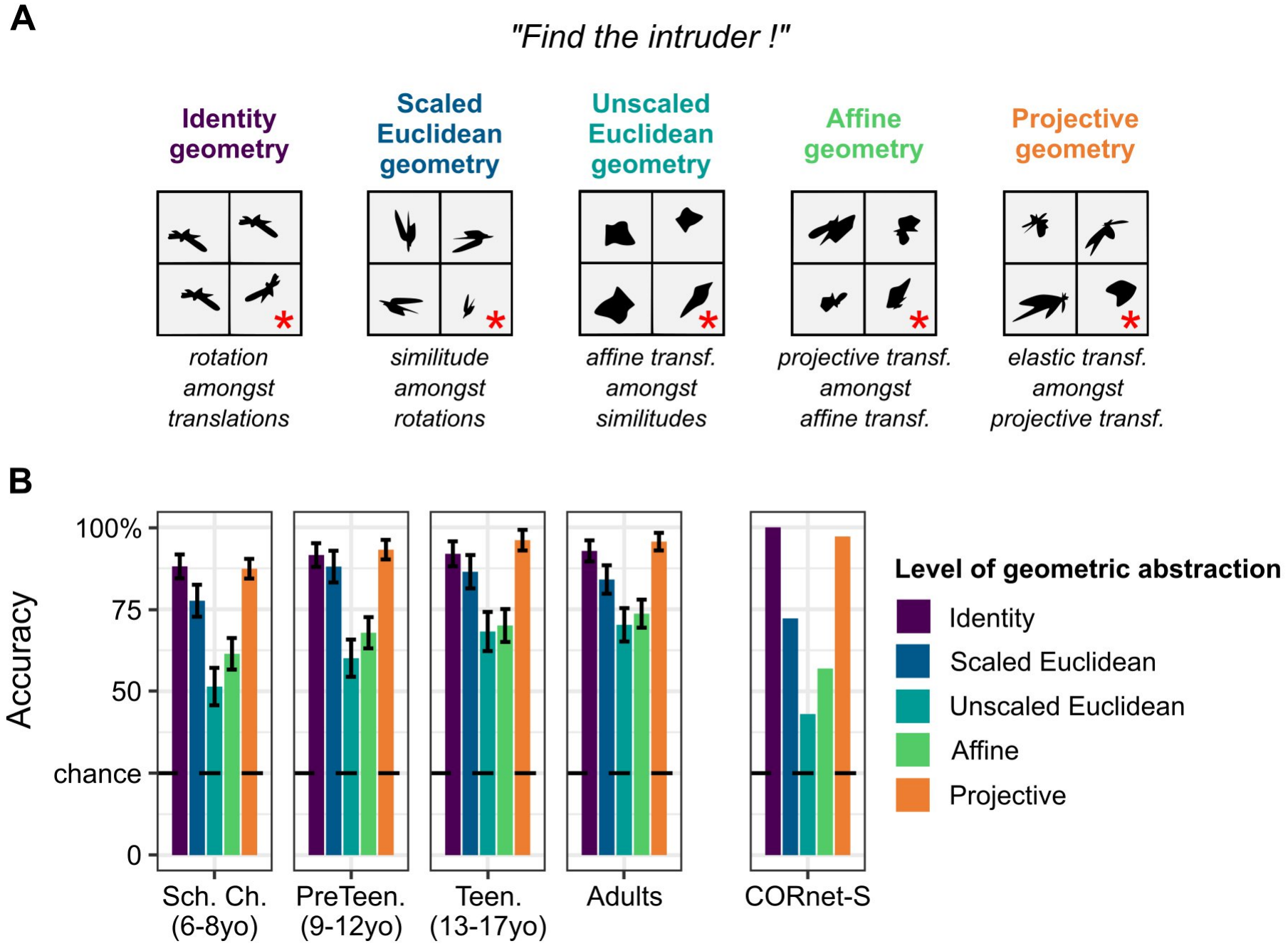
Visual form representations encode properties from various levels of geometric abstraction. (A) Example stimuli for all conditions. For illustration purposes, in this figure the deviant form is systematically located on the bottom right, and identified by a red star. (B) Accuracy by level of geometric abstraction, for each human age group (School Children: N = 70; Preteenagers: N = 71; Teenagers: N = 64; Adults: N = 88) and for CORnet-S’s IT layer. For human data, means and 95% confidence intervals (error bars) were derived from one-way ANOVAs with one between-participant variable for Age group, computed separately for each level of geometric abstraction (6 trials per participant). For CORnet-S, the means presented average over 72 trials per condition.

We tested participants in four different age groups: School Children (N = 70, age 6-8 years), Preteenagers (N = 71, age 9-12 years), Teenagers (N = 64, age 13-17 years) and Adults (N = 88, age 18 years and beyond). Participants from all age groups were able to identify the deviant in all conditions (Bayesian logistic mixed models per age group, Bayes Factors against chance for each condition, BF’s > 100; Figure 2B and Table S3; a detailed description of developmental effects can be found in Table S4). Hence, starting in the early school years, children are able to encode geometric properties from the five levels of geometric abstraction tested. We also fed our stimuli to CORnet-S, a simple convolutional neural network providing a good characterization of the computations performed by the early ventral visual stream (48, 49), and often used as benchmark in geometric cognition research (19, 28). CORnet-S’s “IT” layer encoded enough information to identify the deviants in all our conditions, with accuracy levels correlated to humans (correlation with each age group, Pearson one-tailed *r*’s > 0.94, *p*’s < 0.008; Table S5). Hence, children’s and adults’ success in our task possibly rested on visual processes located in the ventral visual stream.

### The concept of “shape” changes drastically over the course of childhood, and stabilizes at adolescence

While perception encodes properties from various levels of geometric abstraction, some of these properties may not typically be considered relevant to characterize forms. In order to probe intuitions about the defining features of visual forms, we performed a second experiment in which we asked participants to judge whether four forms presented together were “same” or “different” in shape. We designed six different conditions showing forms related by each of the six types of transformations in Klein’s framework (Figure 3A). This second experiment included new groups of participants from the same ages as the previous experiment (School Children: N = 64; Preteenagers: N = 64; Teenagers: N = 70; Adults: N = 89), as well as an additional group of Preschoolers (N = 59, age 3-5 years). Again, we also presented our stimuli to CORnet-S, and used CORnet-S’ IT layer activations to generate simulated responses in our task.

**Figure 3.**
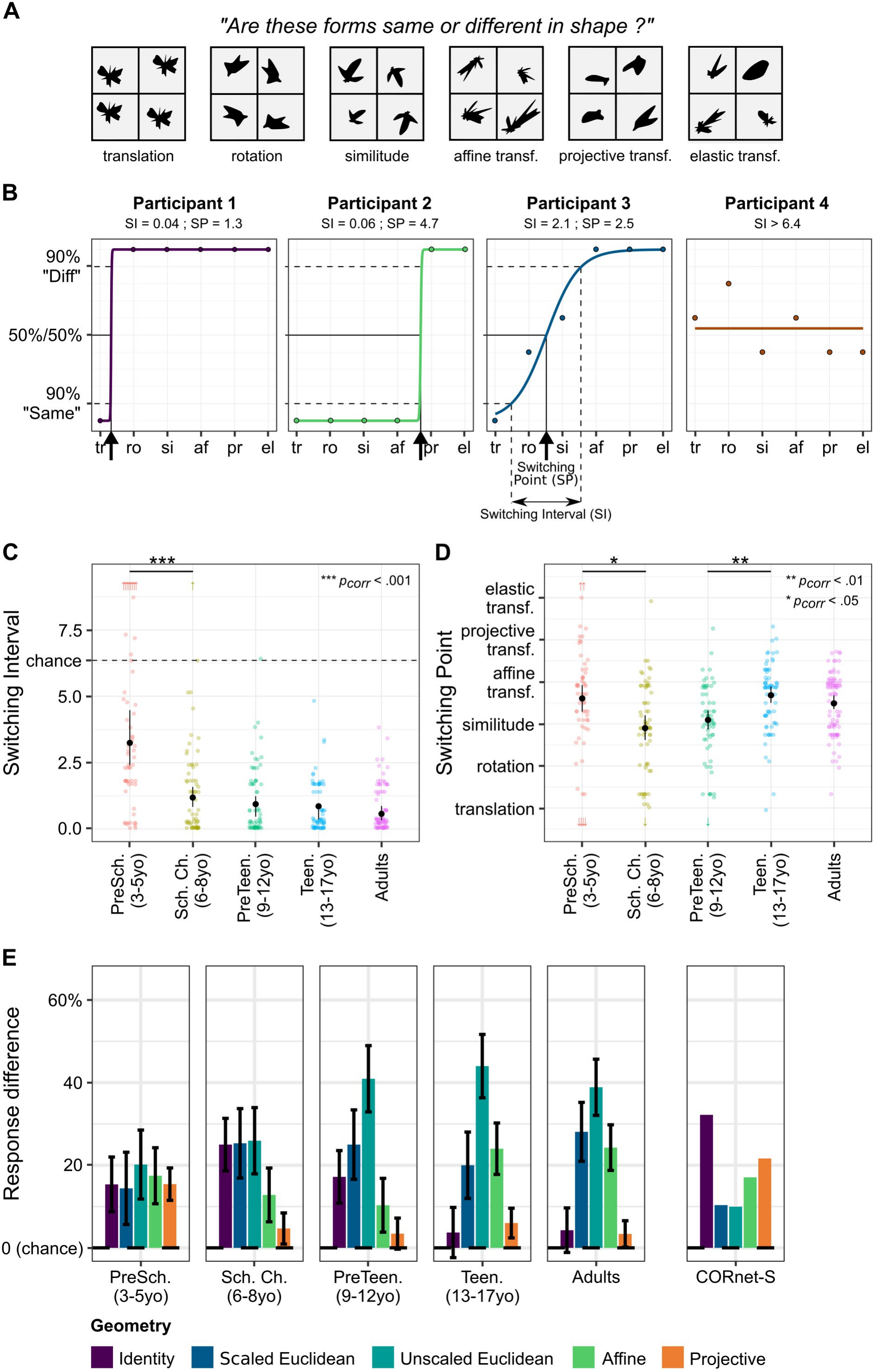
Geometric content of children’s and adults’ concept of “shape”. (A) Example stimuli for all conditions. Each trial showed four forms related by a geometric transformation from Klein’s framework. If a participant defines “shape” by one of the geometries of the framework, they should judge that the forms are the same in shape for this geometry’s associated type of transformation and for all weaker transformations, and that the forms are different in shape for all stronger transformations. (B) Response curves of example participants. Individual responses were fitted with a sigmoid, to extract two parameters for further analyses: Switching Interval (SI) and Switching Point (SP). (C, D) Switching Interval and Switching Point by age group (Preschoolers: N = 59; School Children: N = 64; Preteenagers: N = 64; Teenagers: N = 70; Adults: N = 89). Arrows indicate values outside the y-axis scale. Black dots and error bars show medians and 95% confidence intervals computed by Wilcoxon signed-rank tests. *P*-values from Kruskal-Wallis tests comparing all age groups two by two, Holm corrected; only the significant differences between groups adjacent in age are presented in the figure. (E) Difference in the percentage of “different shape” responses between successive transformation conditions, for each human age group (sample sizes as in C and D) and for CORnet-S’s IT layer. This index estimates the percentage of responses aligned with each geometry. For human data, means and 95% confidence intervals (error bars) were derived from one-way ANOVAs with one between-participant variable for Age group, computed separately for each geometry (5 trials per transformation condition). For CORnet-S, means were computed based on 10,000 simulations, with 30 trials per condition each.

To introduce our analyses, we invite the reader to consider the responses of four example participants (Figure 3B). When presented with translated forms, Participant 1 agreed that the forms had the same shape, but as soon as a rotation was applied, they judged the shapes to be different. The judgments of this participant were thus perfectly aligned with one of Klein’s geometries: Identity geometry. Now consider Participant 2: they answered that the forms were the same in shape even when these forms varied in size, orientation and stretch/skew, and switched to saying that the shape was different once projective transformations were applied. This participant also consistently applied one of Klein’s geometries, this time Affine geometry. Turning to Participant 3, they clearly considered that translations do not alter shape, and that affine transformations do. However, the participant was not sure about rotations and similitudes. This person thus appeared to fluctuate and apply a mixture of geometries (Identity Geometry, Scaled Euclidean Geometry and Unscaled Euclidean Geometry - they clearly did not apply Affine Geometry nor Projective Geometry). Lastly, Participant 4 appeared to respond at chance, with about 50% “different shape” responses in all conditions.

As illustrated in our four example participants, responses in the task were quite variable across individuals, both in terms of response criteria and fluctuations around these criteria. To characterize individual responses, we fitted each participant’s response curve with a sigmoid, and extracted two parameters: the Switching Interval (SI), which represents how swiftly the participant switches from responding “same in shape” to responding “different in shape”; and the Switching Point (SP), which measures the amount of transformation leading participants to switch from responding “same” to “different” (Figure 3B). These two parameters varied systematically across ages. The Switching Interval tended to be shorter in older participants (Figure 3C and Table S15; Kruskal-Wallis tests, main effect of age group: χ²(4,346) = 57.66, *p* < .001; Holm corrected pairwise comparisons of Preschoolers vs. every other group: *p_corr_’s* < .001; all other comparisons: *p_corr_’s* > .38): as participants grew up in age, they tended to stick to just one or two geometries, while young children were sometimes very fluctuant in their responses. Nevertheless, young children were not performing at chance: their SI was much shorter than the expected SI for chance responses (median SI for simulated chance responses = 6.4; Wilcoxon signed-rank tests by group against chance, *p’s* < .01; Table S16).

The analysis of the Switching Point (Figure 3D and Table S15) identified a development in two steps. Preschoolers switched from responding “same” to “different” for rather strong transformations (SP = 3.6; situated between similitudes and affine transformations). The Switching Point value decreased in School Children (SP = 2.9; situated around similitudes), and later increased again, reaching a plateau in Teenagers and Adults (Kruskal-Wallis tests, main effect of age group: χ²(4,346) = 28.84, *p* < .001; Holm corrected pairwise comparisons of School Children or Preteenagers vs. every other group: *p_corr_’s* < .05; all other comparisons: *p_corr_’s* > .75). The larger SP value in Preschoolers was not simply due to their tendency to fluctuate across geometries in their responses, as we observed the same results in an analysis restricted to the participants who used fixed response criteria (i.e., SI < 1; main effect of age group, ANOVA: F(4,190) = 8.42, *p* < .001, *η^2^_p_*= .15; Tukey’s HSD pairwise comparisons of School Children or Preteenagers vs. Preschoolers: *p_corr_*’s < .05; Figure S3). Moreover, even within this subgroup of participants, Preschoolers presented a greater level of inter-individual variability in their Switching Points (Figure S3).

With this overall picture in mind, we then analyzed how the participants from each age group used Klein’s geometries in their judgments. To that avail, we computed the difference in the percentage of “different” responses from one transformation condition to the next. For instance, if a participant applies Affine geometry systematically, like the Participant 2 in Figure 3B, they should give 0% “different” responses up until the affine transformation condition, and 100% “different” responses in all the conditions beyond, resulting in a large difference between affine and projective transformations, and no difference anywhere else. More generally, if a participant relies on one particular geometry, we should measure a large difference in the percentage of “different” responses between the type of transformation characterizing this geometry and the next transformation. If participants use a mixture of geometries (like the Participant 3 in figure 3B), the difference in percentage of “different” responses should be positive at several steps, corresponding to each of the geometries used. Chance responses should yield average differences of 0 on all geometries.

Analyses of the differences in percentage of “different” responses indicated that all age groups used all the geometries tested (Bayesian generalized mixed models per age group, Bayes Factors against chance for each geometry, BF’s > 3.4; Table S9), with the exception of Teenagers and Adults who did not use Identity geometry (Teenagers: BF = 0.12; Adults: BF = 0.77; Table S9). However, and in line with the analysis of Switching Points, children from different age groups did not use geometries to the same extent (Figure 3E and Table S11). Preschoolers distributed their responses evenly across all geometries – thus proving in passing that Preschoolers encode properties from all these geometries. Later, children started dropping the most abstract geometry (Projective geometry; main effect of age group in an ANOVA focused on Projective geometry: F(4,341) = 6.79, *p* < .001, *η^2^_p_* = .07; Tukey’s HSD pairwise comparisons of Preschoolers vs. every other group: *p_corr_’s* < .01), followed by the least abstract geometry (Identity geometry; main effect of age group: F(4,341) = 8.71, *p* < .001, *η^2^_p_* = .09; School Children or Preteenagers vs. Teenagers or Adults: *p_corr_’s* < .05), while increasingly relying on Unscaled Euclidean geometry (main effect of age group: F(4,341) = 6.45, *p* < .001, *η^2^_p_*= .07; Preschoolers vs. Preteenagers, Teenagers or Adults: *p_corr_’s* < .01; School Children vs. Teenagers: *p_corr_* = .013). Interestingly, an analysis applying minimal assumptions to compute “same/different” responses from CORnet-S’s IT layer activations produced responses informed by all geometries, but failed to reproduce the response pattern of any of our age groups (correlations by age group: Pearson one-tailed *r*’s < -0.18, *p*’s > .62; Table S13) – suggesting that, even at young ages, participants’ intuitive definition of “shape” does not solely rest on the ventral visual stream.

Some of our participants protested that they were misled by the familiarisation phase of our experiment, which used photographs to introduce the task. To check whether this may have biased the results, we conducted an additional experiment (total N=671, five age groups from Preschoolers to Adults) without this familiarization phase. This experiment replicated all the results described above (Figure 4): the Switching Interval was above chance in all groups (Wilcoxon signed-rank test, all *p’s* < .001; Table S18) and became increasingly swift with age (Kruskal-Wallis tests, main effect of age group: χ²(4,671)=106.5, *p* < .001; Holm corrected pairwise comparisons of Preschoolers vs. every other group: *p_corr_’s* < .001; School Children vs. Teenagers or Adults: *p_corr_’s* < .01; Preteenagers vs. Adults: *p_corr_*= .002; Table S17). The Switching Point value decreased in School Children, then gradually increased again, until reaching a plateau in Teenagers and Adults (Kruskal-Wallis tests, main effect of age group: χ²(4,671)=29.59, *p* < .001; Holm corrected pairwise comparisons of School Children vs. every other group: *p_corr_’s* < .05; Preteenagers vs. Teenagers: *p_corr_*= .047; Table S17). Again, all the groups used all geometries (BF’s > 5.3, except for Teenagers on Identity geometry: BF = 1.53; Table S10), but with marked differences across groups. While Preschoolers used all geometries to the same extent, older children dropped successively the most abstract and least abstract geometries to eventually converge on Unscaled Euclidean Geometry (Projective geometry - main effect of age group, ANOVA: F(4,666) = 9.36, *p* < .001, *η^2^_p_* = .05; Tukey’s HSD pairwise comparisons of Preschoolers vs. every other group: *p_corr_’s* < .01; Identity geometry - main effect of age group: F(4,666) = 19.24, *p* < .001, *η^2^_p_* = .10; Preschoolers or School Children vs. Preteenagers, Teenagers or Adults: *p_corr_’s* < .01; Unscaled Euclidean geometry: main effect of age group: F(4,666) = 29.88, *p* < .001, *η^2^_p_* = .15; Preschoolers or School Children vs. Preteenagers, Teenagers or Adults: *p_corr_’s* < .001; Preteenagers vs. Teenagers or Adults: *p_corr_’s* < .01; Table S12).

**Figure 4.**
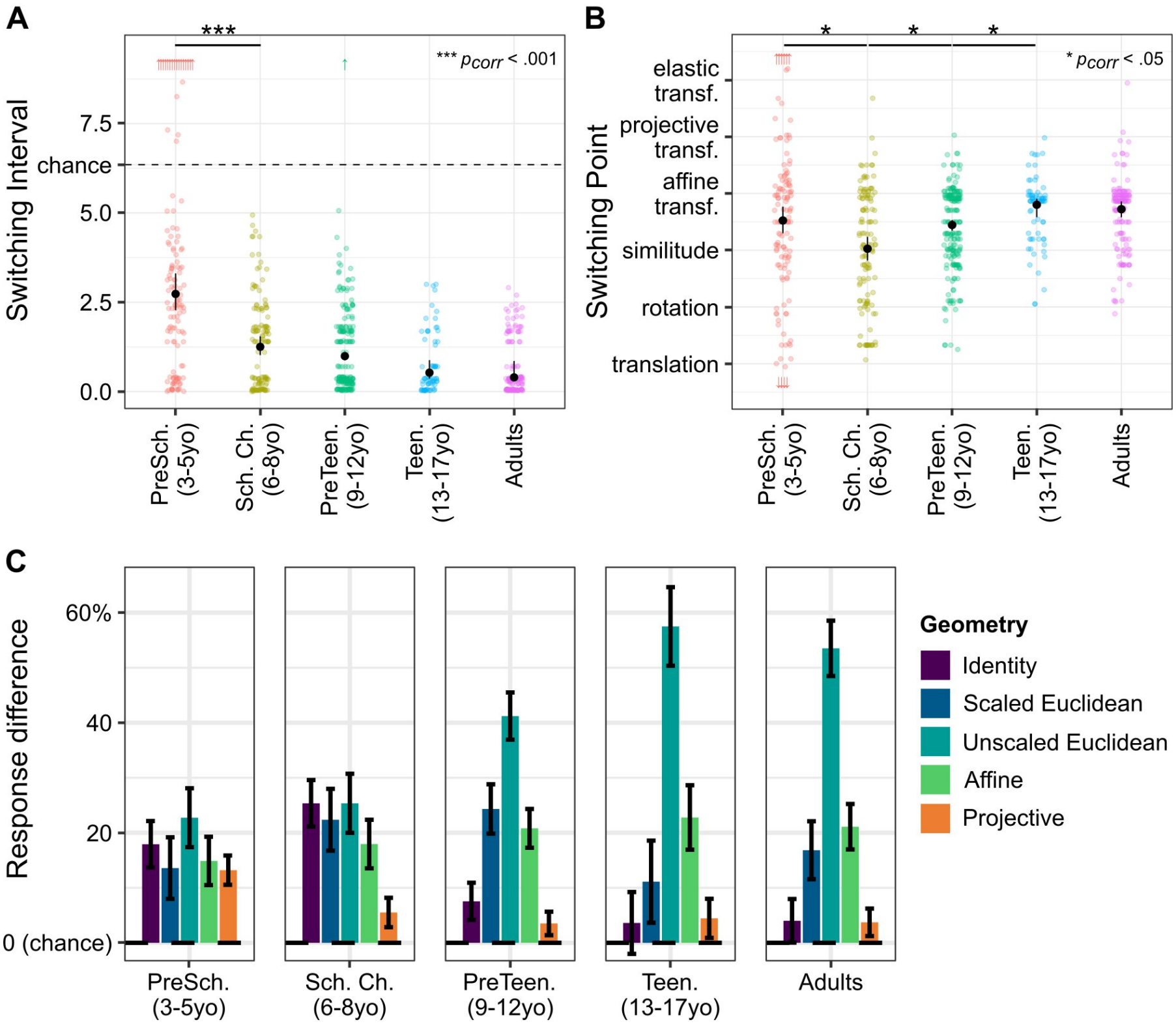
Geometric content of children’s and adults’ concept of “shape” - Replication without a familiarization phase. (A, B) Switching Interval (SI) and Switching Point (SP) by age group (Preschoolers: N = 128; School Children: N = 127; Preteenagers: N = 199; Teenagers: N = 72; Adults: N = 145). Arrows indicate values outside the y-axis scale. Black dots and error bars show medians and 95% confidence intervals computed by Wilcoxon signed-rank tests. *P*-values from Holm-corrected pairwise group comparisons computed using Kruskal-Wallis tests; only the significant differences between groups adjacent in age are presented on the figure. (C) Difference in the percentage of “different” responses between successive transformation conditions, estimating the percentage of responses aligned with each geometry (sample sizes as in A and B). Means and 95% confidence intervals (error bars) were derived from one-way ANOVAs with one between-participant variable for Age group, computed separately for each geometry (5 trials per transformation condition).

So far, we presented findings based on pre-registered age groups, chosen to match groups from previous research (Izard et al., 2022). As these binned age groups may have masked developments occurring at finer time scales, we also conducted a piecewise linear regression on participants’ Switching Points and Switching Intervals, with shared breakpoints across both indices. This analysis confirmed that the concept of “shape” develops in two steps, before reaching a plateau (Original Experiment, 2-breakpoint model: Bayesian Information Criterion (BIC) = 1898, other models with 0 to 5 breakpoints: BIC’s > 1914; Replication Experiment: 2 breakpoints, BIC = 3673; 0-5 breakpoints: BIC’s > 3687; Figures S1 and S2). The 2-breakpoint models gave similar estimates of the pivotal ages across the two experiments and corroborated the developmental pattern identified in our main analyses. Specifically, up until age 6-7 years (first breakpoint, Original Experiment: 6.9 years, 95% CI [6.1, 10.7]; Replication Experiment: 6.2 years, 95% CI [4.8, 8.7]), children became progressively more stable in their response criteria (decrease in Switching Interval), while moving towards less abstract geometries (decrease in Switching Point). Then, after this age, the Switching Interval continued to decrease, while children progressed this time to more abstract geometries (increase in Switching Point), finally reaching the adult pattern around 15 years (second breakpoint, Original Experiment: 15.2 years, 95% CI [11.4, 16.2]; Replication Experiment: 14.8 years, 95% CI [12.6, 16.6]).

## Discussion

While previous research established that humans are able to represent some geometric properties of visual figures from an early age (19–24, 26–28), a characterization of the geometric content of these representations is lacking. To address this gap, here we took advantage of Klein’s Erlangen program to sort geometric concepts into six distinct levels of abstraction, corresponding to six mathematical theories of geometry. We used the same stimuli and tasks to assess all levels of geometric abstraction, and included participants from a wide interval of ages from the early preschool years until adulthood. Our first task assessed whether children and adults encode the geometric properties of visual forms, a sine qua non condition for visual form representations to constitute a foundation for geometric knowledge. Our second task tested which properties are taken to define the “shape” of a form, and which are ignored as irrelevant variations. This second task provides important complementary information to analyse the role of visual form representations in humans’ geometric knowledge, as it is unlikely that properties intuitively dismissed as unimportant will be harnessed in support of geometry learning.

Our findings support two conclusions. First, participants from all ages were able to encode geometric properties from all the levels of geometric abstraction tested (Identity, Scaled Euclidean, Unscaled Euclidean, Affine and Projective). Hence, in Experiment 1, groups of children, teenagers and adults were able to detect intruders defined at each level of geometric abstraction, from the age of 6 years. Moreover, in Experiments 2A and 2B, participants used all levels of geometric abstraction to categorize forms by shape, again demonstrating that they encode variations at all these levels of abstraction – a finding evident in particular in two groups of preschoolers. Adding earlier findings on Topology to this picture (21, 26, 34, 50), our results thus establish that children and adults have access to all the levels of geometric abstraction in Klein’s framework from an early age.

Second, while children’s detection of geometric variations remains stable across all levels of abstraction, their analysis of visual “shape” changes dramatically over the course of development, up until adolescence. Initially, preschoolers attend equally to all levels of geometric abstraction to define “shape”. Next, during the elementary school years, children progressively set aside the most and least abstract levels of descriptions, to eventually converge on one specific level of geometric analysis: Unscaled Euclidean geometry, which characterizes figures up to a rotation and a change in size.

Our focus on shape judgments may seem reminiscent of an influential line of research documenting a “shape bias” in word learning: a tendency to extend novel object names to new items of similar shape, which emerges around the age of 2 years (51, 52). However, the present research differs from the research conducted in the shape bias tradition in three crucial ways. First, we aimed to measure intuitions on spatial properties themselves, because spatial properties constitute the objects of geometry. The shape bias, in contrast, describes intuitions about physical objects, finding that spatial properties (“shape”) play a diagnostic role for defining object categories. Because of these different aims, we did not use a name generalization task as classically done to measure people’s shape bias, but instead designed a new task probing participant’s internal definition of a purely spatial concept, the concept of “shape”. Second, apart from a few exceptions (34, 52–55), research in the shape bias tradition did not attempt to characterize which spatial properties drive the generalization of object names, but rather contrasted spatial against non-spatial properties like texture or color. In contrast, characterizing the spatial properties defining “shape” laid at the heart of our endeavor. Third, shape bias research often relies on forced-choice tasks, where participants need to select an item associated with a given label amongst several alternatives. Such tasks are well suited to compare the impact of different types of cues on people’s judgments. They are however not ideal to delineate the extent of a given category, because participants are forced to choose the best (or least bad) option even when all choices appear suitable (or all appear inacceptable). These types of judgments are precisely those targeted by our same-different task: this task aimed to identify which kind of spatial variations are considered relevant or irrelevant to analyzing visual forms, in the sense that all the figures presented appear to be different or same in “shape”.

As our findings reveal dramatic and protracted changes in children’s and adolescents’ concept of “shape”, they raise questions about the nature of the factors driving this development. For one, it is unlikely that changes in “shape” judgments can be attributed to changes in visual perception, given that the pattern of performance remains stable across ages in our first, deviant detection task. Hence, the relative saliency of the different levels of geometric abstraction remains stable in perception during the whole period where children’s conception of shape is progressively developing. Likewise, it is unlikely that the “shape bias” constraining the meaning of nouns in children and adults bears strong relations with the concept of “shape” probed in our task. In adults, at least, these two constructs are fully dissociated, as the dominant interpretation of “shape” implementing Unscaled Euclidean Geometry does not capture the level of shape variability typically associated with common object categories. To illustrate this point, think for instance of the variable shapes of the categories “chair”, “scissors” or “dog”: for these examples as for many others, objects vary widely in shape within categories, beyond the variations in position, orientation and size tolerated by Unscaled Euclidean Geometry.

Besides the names of objects, natural language also vehicles information about shape in the terms describing the spatial properties of figures (18, 56). Children start to be exposed to this geometric vocabulary before the onset of preschool, albeit at a sparse rate and with large levels of inter-individual differences (56, 57). This exposure is later reinforced as children attend school. It should be noted that the geometric vocabulary presented in school draws from all the levels of geometric abstraction in Klein’s framework: from properties altered by rotations, belonging to the level of Identity geometry (“horizontal”, “vertical”), to the size-sensitive properties of Scaled Euclidean geometry (“1 cm”), Unscaled Euclidean properties defined by angles and length ratios (“circle”, “square”, “right angle”), and up to properties of higher levels of abstraction, resisting affine, projective and/or elastic transformations (“rectangle”, “triangle”, “parallel lines”, “quadrilateral”, “straight”, “inside/outside” …). At first view, one might thus think that learning this vocabulary should not favor one level of geometric description over all the others. Interestingly though, amongst those words, the names of geometric shapes learned in school geometry (“circle”, “square”, “rectangle”, “rhombus”, “parallelogram”, “triangle”, “quadrilateral” …) all describe concepts from the Unscaled Euclidean abstraction level and beyond. In other words, to represent all these concepts, one needs at least the power of Unscaled Euclidean geometry: more abstract geometries would not be sufficient, as they can’t express shape concepts constrained in aspect ratio like “square” or “circle”. It thus appears possible that the concept of “shape” takes its Unscaled Euclidean meaning from the need to encompass all the particular geometric shapes known of children. Under this assumption, children’s concept of “shape” would shift progressively throughout childhood as they build an abstract concept generalizing over particular geometric shapes, and/or when they learn to identify the right level of geometric abstraction associated with each particular geometric shape (58, 59).

In addition to language and formal instruction, the preference for Unscaled Euclidean geometry may also emerge from our experience of space - and possibly experience that is shared by all humans, irrespective of their specific environment or culture. Under this last alternative, Euclidean geometry may constitute a cognitive universal, as philosophers have proposed (12, 60–62), but only later in life. Consistent with this idea, a previous study found that Mundurucu children and adults from the Amazon prioritize Unscaled Euclidean properties (i.e., angle between the two branches of an L figure) over the Scaled Euclidean property of size, just like same-age U.S. participants (22). While other levels of geometric description were not tested in this study, these responses are compatible with a preference for Unscaled Euclidean geometry, in a group of participants without formal education in geometry and speaking a language lexicalizing different spatial features than English (for instance, the Mundurucu language does not quantify angles, and does not lexicalize concepts like “square” or “rectangle”: 63). One reason why changes in size and orientation may be universally dismissed as unimportant is that they describe different 2D projections of a same 3D object as it rotates frontally and moves in depth. Interestingly, in children from industrialized societies the ability to relate 2D and 3D views of objects is a late development, compatible with the timing of the changes documented here. For instance, young children are notoriously bad at judging how 3D objects project on 2D surfaces (13), or at identifying the 2D planar sections of 3D objects (64), and these abilities develop throughout the school years (13, 64).

In conclusion, our studies demonstrate that visual form representations encode properties at all levels of geometric abstractions from an early age, while Unscaled Euclidean geometry emerges as a preferred description of visual forms later in life. These findings are consistent with a foundational role of perception on human geometric knowledge, echoing philosophical theses presenting Euclidean geometry as the “natural geometry” of the human mind but also introducing important qualifications to these theses. Our results also carry important implications for education. As they enter school, young children possess representations with rich and flexible geometric content, which can start and guide their learning of school geometry. Children also come to school with strong intuitions identifying which differences truly matter in visual forms. It is important for teachers to be aware of these intuitions and to understand how they differ from their own adult intuitions, as pedagogical interventions can be needed to orient children’s attention towards relevant spatial properties in the geometry classroom even when these properties appear visually salient to adults.

## Materials and Methods

### Ethics

Experiments were approved by the Comité d’Ethique de la Recherche de l’Université Paris Cité (references 2020-86 and 2020-95). Written informed consent was obtained for all participants. Testing in museums was covered by a partnership agreement between CNRS/Université Paris Cité and Universcience.

### Pre-registration

Experiments were pre-registered before data analysis (Deviant detection task: https://osf.io/rs8af; Shape judgment task - Original experiment: https://osf.io/u9axk; Replication experiment: https://osf.io/693cr). A description of all the revisions made to the pre-registered plans is available in Tables S1 (Deviant Detection Task) and S6 (Shape Judgment Task).

### Deviant Detection Task

#### Participants

The experiment included 293 participants in four age groups: 70 6- to 8-year-olds (“School Children”; 28 girls and 42 boys, mean age 7.50 years, range 6.02-8.98 years, exact age unknown for 9 participants), 71 9- to 12-year-olds (“Preteenagers”; 39 girls and 32 boys, mean age 11.06 years, range 9.01-12.95 years, exact age unknown for 6 participants), 64 13- to 17-year-olds (“Teenagers”; 31 girls and 33 boys, mean age 15.18 years, range 13.04-17.99 years, exact age unknown for 2 participants), and 88 Adults (49 women and 39 men, mean age 38.28 years, range 18.14-66.51 years, exact age unknown for 8 participants). An additional 9 participants were excluded, because their age group was unclear, they were too old for their grade, they were neuroatypical, they had vision problems, or they quit the experiment before entering the test phase.

#### Displays

Each trial showed four forms, where three forms (“standard forms”) were related by the same type of transformation from Klein’s framework and the fourth form (“deviant form”), was obtained by applying the next-level transformation. For instance, in the Unscaled Euclidean condition, the three standard forms were related by similitudes and the deviant form was obtained by applying an affine transformation. To ensure that the forms presented were similar across conditions, their parameters were drawn from the same ranges of values (see Supporting Information for details). A random amount of translation was applied to all stimuli.

#### Procedure

The experimenter first modeled the intruder task with colored disks and photographs. Next, participants were administered a training phase where they had to identify an elastic deviant amongst translated standard forms and received feedback. All participants reached the training criterion (100% correct trials on a 4-trial training block) in one or two blocks. Finally, the testing phase had six trials in each of six different conditions: rotation amongst translations (Identity), similitude amongst rotations (Scaled Euclidean), affine transformation amongst similitudes (Unscaled Euclidean), projective amongst affine transformations (Affine), elastic amongst projective transformations (Projective), elastic transformation amongst translations (catch trials). All participants performed the 36 test trials.

Participants were tested in a science museum. The experiment followed a Sequential Bayes Factor Design, with two stopping rules: at least 58 participants per group, fast estimation of Bayes Factors against chance <3 or >⅓ in each group and condition (see Supporting Information).

#### CORnet-S

To simulate the performance of CORnet-S, we presented the four images in each trial to the network and extracted the activation levels of the AdaptiveAvgPool2d-1 layer (“IT” layer), which performs a global average pooling before the final classification layer. The image eliciting activations most distant from the average response (L2 norm) was taken to be the intruder form identified by the network.

### Shape Judgment Task - Original Experiment

#### Participants

The experiment included 346 participants in five age groups: 59 3- to 5-year-olds (“Preschoolers”; 34 girls and 25 boys, mean age 4.72 years, range 3.18-5.99 years, exact age unknown for 3 participants), 64 6- to 8-year-olds (“School Children”; 36 girls and 28 boys, mean age 7.51 years, range 6.05-8.92 years, exact age unknown for 3 participants), 64 9- to 12-year-olds (“Preteenagers”; 25 girls and 39 boys, mean age 10.78 years, range 9.11-12.98 years, exact age unknown for 10 participants), 70 13- to 17-year-olds (“Teenagers”; 50 girls and 20 boys, mean age 15.16 years, range 13.01-17.60 years, exact age unknown for 5 participants), and 89 Adults (62 women and 27 men, mean age 39.32 years, range 18.55-80.27 years, exact age unknown for 8 participants). An additional 17 participants were excluded, because they were too old for their grade, they were neuroatypical, they had vision problems, someone interfered with their responses, they were not fluent in French, a technical issue occurred, or they quit the experiment before entering the test phase.

#### Displays

Each trial showed four forms related by one type of transformation from Klein’s framework (translation, rotation, similitude, affine transformation, projective transformation, or elastic transformation). . Form parameters were drawn from the same intervals of values in all conditions. A random amount of translation was applied to all stimuli (see Supporting Information for details).

#### Procedure

The task started with a familiarization phase, during which the experimenter modeled the same-different game with colored disks and photographs. Next, in a training phase, participants were presented with translation and elastic transformation trials, and asked to judge whether the forms presented were “same” or “different” in shape. They received feedback associating translation with “same shape”, and elastic transformations with “different shape”. Participants proceeded to test once they had correctly applied these rules in all the trials of a 4-trial training block. They reached this criterion in one to three training blocks. Lastly, the testing phase had five trials in each of the six transformation conditions (translation, rotation, similitude, affine transformation, projective transformation, elastic transformation). On average, participants contributed 29.9 test trials.

Participants were tested in a science museum or in the lab. We again followed a Sequential Bayes Factor Design, with the following stopping rules: at least 51 participants per group, fast estimation of Bayes Factors >3 or <⅓ in each age group for contrasts between consecutive transformations (see Supporting Information).

#### Switching Interval and Switching point

Individual responses to the six transformation conditions were modeled by a logistic function according to the following equation:

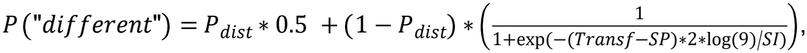

where *P_dist_* is the probability of being distracted and responding randomly, *Transf* is an integer representing the transformation condition (from 1 = translation to 6 = elastic transformation), *SP* is the Switching Point and *SI* is the Switching Interval. Hence, the Switching Point is the level of transformation associated with a 50% probability of responding “different”, and the Switching Interval is the number of transformation steps needed for the participant to switch from 10% to 90% “different” responses. Individual values of *SP*, *SI* and *P_dist_* were estimated by minimizing the posterior likelihood of participants’ responses in the task, using a beta(1,5) prior for *P_dist_* and uniform priors for *SP* and *SI*.

#### Chance performance

We used simulations to compute the value of Switching Interval expected for chance responses (N=10,000 simulations). Simulated responses were forced to be “same” in the translation condition and “different” in the elastic condition, according to the training received by our participants. They were random in all other conditions, with a 50% probability to respond “different”. A Switching Interval and Switching Point were estimated for each simulation using the same procedure as for human responses. We then extracted the median from the distribution of chance SIs.

#### CORnet-S

To model the task, we first computed the activations in CORnet’s IT layer in response to each image in our experiment, and then calculated the variance (L2 norm) between the responses to the four images constituting each trial. Then, we categorized each trial as a “same” or “different” response by comparing this level of variance to a threshold. For each of 10,000 simulations, a threshold value was drawn at random from the interval between the mean variance of translation training trials and the mean variance of elastic transformation training trials. The main text reports the network responses averaged across simulations and trials.

#### Piecewise regression analyses by age

To complement analyses by age groups, we performed piecewise linear regressions on participants’ Switching Intervals and Switching Points. Participants detected as outliers by a Rosner’s generalized extreme Studentized deviate test (N = 17) were not included in this analysis. The piecewise models had two constraints: the breakpoints were the same for SIs and SPs, and the developmental process ended with a plateau (zero slopes on SIs and SPs after the last breakpoint). Participants SIs and SPs were fitted with 0- to 5-breakpoint models using least squares, and Bayesian Information Criterion (BIC) was used to select the best model. 95% Confidence Intervals were computed by bootstrap (N=10,000 samples).

### Shape Judgment Task - Replication Experiment

#### Displays and Procedure

The task was exactly the same as the original experiment, except that we omitted the familiarization phase with colored circles and photographs. The experiment used three stopping rules: at least 51 participants per group, fast estimation of Bayes Factors >5 or < ^1^/_5_ in each age group for contrasts between consecutive transformations, end of a testing period contracted with the host museum (see Supporting Information).

#### Participants

A total of 671 participants were included in five age groups: 128 3- to 5-year-olds (“Preschoolers”; 65 girls and 63 boys, mean age 4.81 years, range 3.08-5.98 years, exact age unknown for 5 participants), 127 6- to 8-year-olds (“School Children”; 68 girls and 59 boys, mean age 7.61 years, range 6.00-8.99 years), 199 9- to 12-year-olds (“Preteenagers”; 95 girls and 104 boys, mean age 10.93 years, range 9.01-12.99 years, exact age unknown for 9 participants), 72 13- to 17-year-olds (“Teenagers”; 36 girls and 36 boys, mean age 14.84 years, range 13.01-17.84 years, exact age unknown for 1 participant), and 145 Adults (86 women and 59 men, mean age 39.85 years, range 18.14-81.24 years, exact age unknown for 5 participants). An additional 55 participants were excluded, because their age group was unclear, they were too old for their grade, they were neuroatypical, they had audition problems, someone interfered with their responses, they were not fluent in French, or they quit the experiment before entering the test phase.

Participants reached the training criterion in one to five blocks. On average, they contributed 29.8 test trials. Twenty-two participants were detected as outliers in Switching Interval and/or Switching Point and excluded from the piecewise regression analysis.

### Data and Code availability

The datasets and analysis scripts supporting our findings are available online (Experiment 1: https://nuage.u-paris-sciences.fr/index.php/s/mWTdbDJpAXx9EnB; Experiments 2A and 2B: https://nuage.u-paris-sciences.fr/index.php/s/rzqmowSrJmx4nic)^1^. Note that some information cannot be shared for confidentiality reasons, as per our IRB agreement (e.g., exact testing dates). Experimental materials are available from the corresponding authors upon request.

## Acknowledgments

This work was funded by the Agence Nationale de la Recherche (ANR) (JCJC Project “Geometries” ANR-17-CE28-0011 to VI, PRC Project “GeometriesReturn” ANR-24-CE28-1866 to VI), the European Research Council (ERC) (FP7 Stg Project “MathConstruction” 263179 to VI), a doctoral fellowship from Université Paris Cité (UPC) to LP, the Centre National de la Recherche Scientifique (CNRS) and Université Paris Cité. We thank Universcience’s Palais de la Découverte (Marielle Vergès) and Cité des Sciences et de l’Industrie (Claire Le Forestier) for hosting our experiments; and for thoughtful comments on our findings: Olivier Mascaro, Valeria Giardino, Yacin Hamami, Daniel S. Sutherland, Barbu Revencu, Nicolas Millot, Karim N’Diaye, Dirk Schlimm, Marcus Giaquinto, Hippolyte Gros, Cassandra Potier-Watkins, Sophie Pezet, T.R. Virgil and the members of the “Language & Cognition” team at the Integrative Neuroscience and Cognition Center (INCC). We used AI tools to conduct literature searches and improve the stylistic quality of this paper.

## Footnotes

1 For the purpose of reviewing, these files were posted on our institution’s servers. We intend to move them to a public repository (Zenodo) when the manuscript is published.

