## Supporting Information for "Geometric content of visual form representations across development"

#### Outline

This Supporting Information is divided in two main sections for Deviant Detection Task and Shape Judgment Task. For each task, we provide extended methods and detailed statistics for the analyses presented in the main text. We also present methods and results for additional analyses.

#### Experiment 1 (Deviant Detection Task)

##### Supporting Information Text

##### Extended Materials and Methods

**Ethics.** The study was approved by the Comité d’Ethique de la Recherche de l’Université Paris Cité (reference 2020-86 and 2020-95). Testing was conducted in a science museum in Paris and was covered by a partnership agreement between CNRS/Université Paris Cité and Universcience. All volunteers aged at least 6 years could take part in the study. Written informed consent was obtained for all participants. Families were reminded that participation was voluntary. They could retract their data during a 6-month period following the test date.

**Pre-registration.** The study was pre-registered on October 29th 2021 (https://osf.io/rs8af), about half-way through data collection. As the study progressed, some aspects of our initial pre-registered plan were revised (e.g., more complex models were fitted thanks to increased computing power, exclusion criteria were added). A list of all the revisions and their rationale is available in Table S1.

**Participants.** All participants were tested in a science museum in Paris in Fall 2021. The study included a total of 293 participants in four age groups: 70 6- to 8-year-olds (“School Children”, 28 girls and 42 boys, mean age 7.50 years, range 6.02-8.98 years, exact age unknown for 9 participants), 71 9- to 12-year-olds (“Preteenagers”, 39 girls and 32 boys, mean age 11.06 years, range 9.01-12.95 years, exact age unknown for 6 participants), 64 13- to 17-year-olds (“Teenagers”, 31 girls and 33 boys, mean age 15.18 years, range 13.04-17.99 years, exact age unknown for 2 participants), and 88 Adults (49 women and 39 men, mean age 38.28 years, range 18.14-66.51 years, exact ages unknown for 8 participants). An additional 9 participants were excluded, because their age group was unclear (1 participant), they were too old for their grade (1 Preteenager and 3 Teenagers), they were neuroatypical (1 Preteenager, 1 Adult), they had uncorrected vision impairments (1 Adult), or because they quit the experiment before entering the test phase (1 School child). Lastly, we planned to exclude trials that were responded too quickly (Response Time < 50ms), but no test trial needed to be excluded for this reason.

**Displays.** Forms were generated with Matlab using a house-made library of functions. The initial steps of the form generation procedure were inspired by previous work (1). We first generated a random n-vertice polygon by drawing n points from n sectors around a center point, situated at a distance of 0.5 to 4.5 arbitrary units from this center, and then applied smoothing to this polygon. Next, transformations from Klein’s framework were applied to the smoothed polygons, to obtain the images serving as stimuli. Each image was characterized by five parameters: the number of vertices in the original polygon (Projective-level property), a parameter measuring the amount of projective distortion (Affine-level property), a skew parameter (Unscaled Euclidean-level property), the form area (Scaled Euclidean-level property), and an amount of rotation (Identity-level property). The function implementing affine transformations skewed one coordinate towards the other by 0° (shear = 0.0) to 45° (shear = 1.0). Projective transformations were constrained so that the line projected to infinity was orthogonal to one of the peaks of the form, and situated at a given distance from this peak. Forms situated closer to the line projected to infinity tend to be more distorted. Accordingly, we estimated distortion as follows: $distort = 1 + \left(\frac{r_0}{d+r_0}\right)^2$, with $r_0$ the diameter of the original form at its peak, and $d$ the distance between the line projected to infinity and this peak[2]. Lastly, all forms were also applied a random amount of translation, with the sole constraint that the form should not exceed the image borders.

Each trial showed four forms: three forms were related by one type of transformation from Klein’s framework (standard forms) and a fourth form obtained by applying a next-level transformation (deviant). The transformation applied to contrast the deviant vs. standard forms was strong enough to have visible effects (rotation: 120° change in orientation; similitude: 1:3 change in area; affine transformation: shear of 1.0; projective transformation: distortion of 1.5; elastic transformation: form generated based on a 8 vs. 35 vertices polygon). The direction of the transformation applied to the deviant form with respect to the other forms was counterbalanced across trials (rotation: clockwise vs. counterclockwise; similitude: increase vs. decrease in area; affine transformation: with vs. without shear; projective transformation: with vs. without projective distortion; elastic: fewer vs. more generating vertices). Apart for the parameter defining the deviant, other parameters either varied across all four forms (parameters associated to lower-level transformations than the transformation defining the deviant, e.g. orientation and size for a trial showing an affine deviant amongst similitudes) or were fixed across forms (parameters associated to higher-level transformations, e.g. projective distortion and number of polygon vertices for a trial showing an affine deviant amongst similitudes). In all conditions, the parameters were drawn from the same ranges of values (rotation: -120° to 120°; area: 6 to 18% of the image surface; shear: 0.0 to 1.0; projective distortion: 1.1 to 1.6; number of polygon vertices: 8 to 35). For parameters varying in all four forms, values were drawn from four adjacent intervals covering the whole range, with the constraint that the values from the end intervals could not be assigned to the deviant form. Values of parameters that were fixed in all four forms were drawn randomly from the whole range. For each condition and deviant direction, 36 different trials were generated. Three trials were randomly selected from this pool for each participant.

We also generated training and catch trials showing an elastic deviant amongst translated forms. Concretely, in these trials, the deviant contrasted from the other forms in all the parameters manipulated in our task (orientation, area, shear, projective distortion, number of generating vertices). Again, we generated trials in advance (68 training trials, 72 catch trials) and randomly selected trials from this pool for each participant.

**Procedure.** The task started with a familiarization phase, where they watched two fictional characters play a deviant detection task on colored disks and photographs. Next, participants were administered a training phase during which they had to identify an elastic deviant amongst translated standard forms, with feedback provided by the game characters. Blocks of four training trials were administered until the participant successfully solved all four trials in a block, or performed eight blocks without reaching the training criterion. The vast majority of included participants passed the training phase in just one block, except for 3 participants who needed two blocks (2 School Children and 1 Teenager).

Next, during the testing phase, participants were administered up to six trials in each of six conditions: rotation amongst translations (testing the Identity level of geometric abstraction), similitude amongst rotations (Scaled Euclidean level), affine transformation amongst similitudes (Unscaled Euclidean level), projection amongst affine transformations (Affine level), elastic transformation amongst projections (Projective level), elastic transformation amongst translations (catch trials). The experiment was structured in blocks showing two trials from each condition (one in each direction), ensuring that the conditions were distributed evenly, even if a participant quitted early. All included participants performed 36 test trials. Also, the vast majority of the participants reached perfect performance on catch trials, except for 5 School Children, 1 Preteenager and 1 Adult. As we did not pre-register an exclusion criterion based on catch trials performance, these participants were included in the analyses presented in the main text. Excluding these participants does not alter the results of the experiment (see “Additional Results” section below).

[2] For instance, if such projective transformation was applied to two diameters of a circle centered on the form center, one along the peak of the form and one orthogonal to it, the ratio between the length of the two transformed diameters would be *2 - distproj*. Hence, this ratio is close to 1.0 (little distortion) for values of *distproj* around 1.0 and close to 0.0 (strong distortion) for values of *distproj* around 2.0.

**Sample size rationale.** Rather than using predetermined sample sizes, we implemented a Sequential Bayes Factor design (2). Hence, sample sizes were determined by two stopping rules. First, each group needed to have a minimum of 58 participants. This number was estimated through an a-priori power analysis run in G*Power [version 3.1.9.7 (3)], for a one-way ANOVA with four levels and a medium-sized effect ($f = 0.25$). The second stopping rule allowed testing to continue until Bayes Factors comparing performance to chance reached a predetermined threshold for each age group and condition (BF’s < ⅓ or > 3). Analyses evaluating whether the stopping rules were reached were conducted at the end of each testing day starting from the date of submission of the preregistration, to inform data collection for the next day. To that avail, for any age group counting at least 58 participants, we fitted a Bayesian logistic mixed model to the participants’ responses, with one fixed effect for condition (five levels corresponding to the five levels of geometric abstraction tested, no catch trial) and a random intercept by participant, using the function stan_glmer from R package rstanarm. Bayes Factors comparing performance to chance (25%) in each condition were computed by querying these fits using R packages emmeans and bayestestR. At the end of the project, we reproduced these analyses for our final samples [R 4.6.1 (4); packages used: rstanarm - version 2.32.2 (5), emmeans - version 2.0.4 (6), bayestestR - version 0.19.0 (7)]. The results are reported in Table S2.

**Main analyses of humans’ data.** All analyses were run in R 4.6.1 (4). First, we computed Bayesian statistics to determine whether participants were able to detect deviants at each level of geometric abstraction. Using the function brm from R package brms [version 2.23.0 (8)], we fitted a Bayesian mixed model in each age group with one fixed effect for Condition (5 levels corresponding to the five levels of geometric abstraction tested, no catch trial), and a random term for Participant with random slopes by Condition and random correlations across random slopes and intercept. We also tried to fit a generic model using the data from all the groups, but this model failed to converge. We defined weakly informative priors on model parameters: normal distribution centered on chance performance for the model intercept (Normal(logit(0.25),3)), normal distribution centered on 0 for the fixed effects of Condition (Normal(0,3)), half-Cauchy distribution for the standard deviations of random effects (half-Cauchy(0,1)), and uniform distribution for the correlations between random effects. We then used the function hypothesis from package brms to compute posterior evidence ratios comparing participants’ performance to chance (25%) in each age group and condition (Table S3). Note that, since our priors are symmetric around chance performance (prior evidence ratios = 1.0), Bayes Factors are equal to posterior evidence ratios for these analyses.

Second, to assess the development of the perception of geometry across ages, we performed ANOVAs separately on each geometric condition, with one between-participant variable for age group (four levels). Significant effects of age group were explored with pairwise comparisons of groups using R package emmeans [version 2.0.4 (6)], adjusted for multiple comparisons using Tukey’s HSD (Honestly Significant Difference) test. The results of these analyses are detailed in Table S4.

**CORnet-S.** To simulate the performance of CORnet-S, we presented the four images from each of our trials to the network and extracted the activation levels of the AdaptiveAvgPool2d-1 layer (“IT” layer), which performs a global average pooling before the final classification layer. The image differing the most from the average response (L2 norm) was taken to be the deviant form identified by the network. We used Pearson’s one-tailed method to measure correlations in averaged accuracy across geometric conditions (no catch trial) between the network and each age group. The results are reported in Table S5.

**Data and Code availability.** The datasets and analysis scripts supporting our findings are available online (https://nuage.u-paris-sciences.fr/index.php/s/mWTdbDJpAXx9EnB)[3]. Note that some information cannot be shared for confidentiality reasons, as per our IRB agreement (e.g., exact testing dates). Experimental materials are available from the corresponding authors upon request.

[3] For the purpose of reviewing, these files were posted on our institution’s servers. We intend to move them to a public repository (Zenodo) when the manuscript is published.

#### Additional Results

In addition to main trials, the testing phase included catch trials that showed an elastic deviant amongst translated forms. Across all age groups, 7 participants did not reach perfect performance on these catch trials: 5 School Children (1 child with 2/6 correct trials, 1 child with 4/6 correct trials, 3 children with 5/6 correct trials), 1 Preteenager (5/6 correct trials), and 1 Adult (5/6 correct trials). We reproduced all our analyses without these participants to verify the robustness of the results. These analyses replicate all the results of our main analyses: participants from all age groups were able to identify the deviant in all conditions (all BFs $> 100$), performance improved with age in the Scaled Euclidean condition, Unscaled Euclidean condition, Affine condition and Projective condition (main effects of age group: F’s $> 2.73$, *p’s* $< .05$), and human responses correlated with responses generated from activations in CORnet-S’s IT layer (one-tailed correlations by age group, Pearson $r$’s $> 0.94$, $p$’s $< .01$).

### Tables

#### Table S1. Experiment 1 - Deviations from the preregistered plans.

| # | Timing | Description and Rationale |
|---|---|---|
| 1 | Before data access | ***Missing or unclear demographic data***<br>Our pre-registration didn’t include some cases we encountered while collecting the data:<br>- For some participants, their **declared age did not match the date of birth provided**. A tolerance of 1 month was allowed for children who over- or underestimated their age, and a tolerance of 1 year for adults. If the difference exceeded the tolerance, we removed the date of birth and used the declared age plus 6 months in our analyses, except if the difference resulted in a switch of age group (see exclusion criteria below). We also used declared age when the date of birth reported was incomplete.<br>- **Some children were too young for their grade** (more than one year ahead). Unless the experimenter made an explicit note about the child’s unusual grade level, we removed school grade since it may be a typo. |
| 2 | Before data access | ***Additional exclusion criteria***<br>Our pre-registered exclusion criteria didn’t include some cases we encountered while collecting the data:<br>- **Participants with non-corrected visual impairments** were excluded, to avoid potential differences in responses due to sensory impairments.<br>- Since most of our main analyses were based on age groups, we excluded **participants whose declared age did not match the date of birth provided** if the difference exceeded the tolerance defined above and this resulted in a switch of age group.<br>- **Some children were too old for the school grade they reported.** We excluded them because this may indicate that these children suffered from learning impairments. A 3-month tolerance was applied to take into account the case of children delayed at the start of school. |
| 3 | After results known | ***Full random structure in the Bayesian mixed models used to make inferences from Bayes Factors***<br>We compared participants’ performance to chance using Bayes Factors both to apply our stopping rule and to make inferences about deviant detection. Stopping rule analysis had to be conducted at the end of each testing day to inform data collection for the following day. Hence, we were time-constrained and considering our computing power at the time, we could not fit complex mixed models. That’s why we pre-registered Bayesian mixed models with one fixed effect for Condition and a random intercept by participant, using R package rstanarm. At the end of the project, as we were conducting final analyses, we decided to use a more complex model with random slopes by Condition and random correlations between random effects. Due to fitting issues, we switched to R package brms for this final analysis. |
| 4 | After results known | ***Additional analyses without participants who did not reach perfect performance on catch trials***<br>Since we did not pre-register an exclusion criterion based on catch trials performance, participants who did not reach perfect performance on these trials ($N = 7$) were included in our main analyses. However, we also reproduced all our analyses without these participants to verify the robustness of the results. |
| 5 | After results known | ***Additional analysis to compare humans’ and CORnet-S’s performance***<br>The preregistration only covered the analyses of human data. However, over the past few years it has become common to compare humans’ and neural models’ performance in the geometric cognition literature. We thus decided to feed our stimuli to CORnet-S, the model most commonly used in the field. |
| 6 | After results known | ***Exploratory analyses not conducted***<br>Some exploratory analyses were planned but not performed (analyses on the responses based on participants’ exact ages and on their school level, analyses of response times). |

**Table S2. Experiment 1 - Bayes Factors comparing participants’ accuracy to chance in each age group and condition, computed to apply stopping rules.** We fitted one Bayesian logistic mixed model per age group, with one fixed effect for Condition (five levels corresponding to the five conditions, no catch trial) and a random intercept by Participant, using the default priors of rstanarm. School Children: $N = 70$; Preteenagers: $N = 71$; Teenagers: $N = 64$; Adults: $N = 88$. Chance level = 25%.

| Age group | Identity | Scaled Euclidean | Unscaled Euclidean | Affine | Projective |
| --- | --- | --- | --- | --- | --- |
| School Children (6-8yo) | $BF > 100$ | $BF > 100$ | $BF > 100$ | $BF > 100$ | $BF > 100$ |
| Preteenagers (9-12yo) | $BF > 100$ | $BF > 100$ | $BF > 100$ | $BF > 100$ | $BF > 100$ |
| Teenagers (13-17yo) | $BF > 100$ | $BF > 100$ | $BF > 100$ | $BF > 100$ | $BF > 100$ |
| Adults | $BF > 100$ | $BF > 100$ | $BF > 100$ | $BF > 100$ | $BF > 100$ |

**Table S3. Experiment 1 - Bayes Factors comparing participants’ accuracy to chance in each age group and condition, computed to determine which type of deviant could be detected.** We fitted one Bayesian mixed model per age group, with one fixed effect for Condition (five levels corresponding to the five conditions, no catch trial) and a random term for Participant with random slopes by Condition and random correlations. The model used the following priors: a normal distribution centered on chance performance for the model intercept ($Normal(logit(0.25),3)$), a normal distribution centered on 0 for fixed effects ($Normal(0,3)$), a half-Cauchy distribution for standard deviations of random effects ($Cauchy(0,1)$), and a uniform distribution for correlations between random effects. School Children: $N = 70$; Preteenagers: $N = 71$; Teenagers: $N = 64$; Adults: $N = 88$. Chance level = 25%.

| Age group | Identity | Scaled Euclidean | Unscaled Euclidean | Affine | Projective |
| --- | --- | --- | --- | --- | --- |
| School Children (6-8yo) | $BF > 100$ | $BF > 100$ | $BF > 100$ | $BF > 100$ | $BF > 100$ |
| Preteenagers (9-12yo) | $BF > 100$ | $BF > 100$ | $BF > 100$ | $BF > 100$ | $BF > 100$ |
| Teenagers (13-17yo) | $BF > 100$ | $BF > 100$ | $BF > 100$ | $BF > 100$ | $BF > 100$ |
| Adults | $BF > 100$ | $BF > 100$ | $BF > 100$ | $BF > 100$ | $BF > 100$ |

**Table S4. Experiment 1 - Effect of age group on participants’ accuracy in each geometric condition.** For each geometric condition, the main effect of Age group was tested in an ANOVA with one between-subject variable for Age group (five levels: School Children, Preteenagers, Teenagers, Adults). Estimated Marginal Means and 95% Confidence Intervals are reported in the upper part of the table. Significant effects of Age group were followed up by means of pairwise comparisons between groups, adjusted for multiple comparisons using Tukey’s HSD (Honest Significant Difference) test (lower part of the table). School Children: $N = 70$; Preteenagers: $N = 71$; Teenagers: $N = 64$; Adults: $N = 88$. Each participant contributed six trials per condition. * : $p < .05$; ** : $p < .01$; *** : $p < .001$.

| Age group | Identity | Scaled Euclidean | Unscaled Euclidean | Affine | Projective |
|---|---|---|---|---|---|
| School Children | 88.1% [84.5, 91.7] | 77.6% [72.7, 82.5] | 51.4% [45.7, 57.1] | 61.4% [56.6, 66.2] | 87.4% [84.4, 90.4] |
| Preteenagers | 91.5% [87.9, 95.2] | 88.0% [83.2, 92.9] | 60.1% [54.4, 65.8] | 67.8% [63.1, 72.6] | 93.2% [90.2, 96.2] |
| Teenagers | 91.9% [88.1, 95.7] | 86.5% [81.4, 91.6] | 68.2% [62.3, 74.2] | 70.1% [65.0, 75.1] | 96.1% [92.9, 99.2] |
| Adults | 92.8% [89.6, 96.0] | 84.1% [79.7, 88.4] | 70.3% [65.2, 75.4] | 73.7% [69.4, 78.0] | 95.6% [93.0, 98.3] |
| **Main effect of age group** | $F(3,289) = 1.32$, $p = .27$<br>$\eta^2 = .01$ | $F(3,289) = 3.42$, $p = .018$ *<br>$\eta^2 = .03$ | $F(3,289) = 9.26$, $p < .001$ ***<br>$\eta^2 = .09$ | $F(3,289) = 4.83$, $p = .003$ **<br>$\eta^2 = .05$ | $F(3,289) = 6.98$, $p < .001$ ***<br>$\eta^2 = .07$ |
| Preteenagers – School Children | - | $t(289) = 2.99$, $p_{corr} = .016$ * | $t(289) = 2.12$, $p_{corr} = .15$ | $t(289) = 1.87$, $p_{corr} = .25$ | $t(289) = 2.70$, $p_{corr} = .037$ * |
| Teenagers – School Children | - | $t(289) = 2.47$, $p_{corr} = .067$ | $t(289) = 4.00$, $p_{corr} < .001$ *** | $t(289) = 2.44$, $p_{corr} = .072$ | $t(289) = 3.94$, $p_{corr} < .001$ *** |
| Adults – School Children | - | $t(289) = 1.95$, $p_{corr} = .21$ | $t(289) = 4.85$, $p_{corr} < .001$ *** | $t(289) = 3.75$, $p_{corr} = .001$ ** | $t(289) = 4.03$, $p_{corr} < .001$ *** |
| Teenagers – Preteenagers | - | $t(289) = -0.44$, $p_{corr} = .97$ | $t(289) = 1.95$, $p_{corr} = .21$ | $t(289) = 0.63$, $p_{corr} = .92$ | $t(289) = 1.32$, $p_{corr} = .55$ |
| Adults – Preteenagers | - | $t(289) = -1.19$, $p_{corr} = .63$ | $t(289) = 2.63$, $p_{corr} = .045$ * | $t(289) = 1.79$, $p_{corr} = .28$ | $t(289) = 1.20$, $p_{corr} = .63$ |
| Adults – Teenagers | - | $t(289) = -0.70$, $p_{corr} = .90$ | $t(289) = 0.51$, $p_{corr} = .96$ | $t(289) = 1.08$, $p_{corr} = .70$ | $t(289) = -0.21$, $p_{corr} = 1.00$ |

**Table S5. Experiment 1 - Pearson's one-tailed correlation of average accuracy across geometric conditions between CORnet-S and each age group.** We compared average accuracy across geometric conditions for CORnet-S’s last convolutional layer (AdaptiveAvgPool2d-1 or “IT” layer) and humans per age group (no catch trial; $N = 6$ trials in each of the five geometric conditions for human participants, $N = 72$ for the model). School Children: $N = 70$; Preteenagers: $N = 71$; Teenagers: $N = 64$; Adults: $N = 88$. CI: confidence interval; *LL*: lower limit. ** : $p < .01$.

| Age group | $r$ | 95% CI (*LL*) | $t(3)$ | $p$ |
| --- | --- | --- | --- | --- |
| School Children | 0.98 | 0.82 | 8.85 | .002 ** |
| Preteenagers | 0.94 | 0.53 | 4.86 | .008 ** |
| Teenagers | 0.96 | 0.62 | 5.59 | .006 ** |
| Adults | 0.98 | 0.85 | 9.75 | .001 ** |

### Experiments 2A and 2B (Shape Judgment Task – Original and Replication Experiments)

#### Supporting Information Text – Extended Material and Methods

##### Experiment 2A (Original Experiment)

**Ethics.** Experiments 2A and 2B were covered by the same agreements as Experiment 1. All volunteers aged at least 3 years could take part in the study. Written informed consent was obtained for all participants. Families were reminded that participation was voluntary. They could retract their data during a 6-month period following the test date.

**Pre-registration.** Experiment 2A was pre-registered on October 24th 2021 (https://osf.io/u9axk), about half-way through data collection. A list of all the revisions made to the preregistered plans and their rationale is available in Table S6.

**Participants.** Most participants were tested in science museums in Fall 2020 or Fall 2021, except for 11 participants tested in the lab in Summer 2021. A total of 346 participants were included in five age groups: 59 3- to 5-year-olds (“Preschoolers”, 34 girls and 25 boys, mean age 4.72 years, range 3.18-5.99 years, exact age unknown for 3 participants), 64 6- to 8-year-olds (“School Children”, 36 girls and 28 boys, mean age 7.51 years, range 6.05-8.92 years, exact age unknown for 3 participants), 64 9- to 12-year-olds (“Preteenagers”, 25 girls and 39 boys, mean age 10.78 years, range 9.11-12.98 years, exact age unknown for 10 participants), 70 13- to 17-year-olds (“Teenagers”, 50 girls and 20 boys, mean age 15.16 years, range 13.01-17.60 years, exact age unknown for 5 participants), and 89 Adults (62 women and 27 men, mean age 39.32 years, range 18.55-80.27 years, exact age unknown for 8 participants). An additional 17 participants were excluded, because they were too old for their grade (1 Teenager), they were neuroatypical (1 School Child, 1 Preteenager, 2 Adults), they had uncorrected vision impairments (1 Adult), someone interfered with their responses (2 Preschoolers, 1 School Child, 1 Teenager, 2 Adults), they were not fluent in French (2 Preschoolers, 1 Adult), a technical issue occurred (1 Adult), or they quit the experiment before entering the test phase (1 Preschooler). Lastly, we planned to exclude trials that were responded too quickly (Response Time $<$ 50ms), but no test trial needed to be excluded for this reason.

**Displays.** Each trial showed four forms related by a given type of transformation from Klein’s framework: translation, rotation, similitude, affine transformation, projection, or elastic transformation. Forms were generated with Matlab using the same functions as Experiment 1. The form generation parameters could either be different across all four forms of a trial, or equal in all four forms. They were drawn from the same ranges of values as in Experiment 1 (rotation: -120° to 120°; area: 6 to 18% of the image surface; shear: 0.0 to 1.0; projective distortion: 1.1 to 1.6; number of polygon vertices: 8 to 35). Parameter values were generated following the same procedure as in Experiment 1: for parameters varying across all four forms, they were drawn from four adjacent intervals covering the whole range; and for parameters fixed in all four forms one value was drawn from the whole range. We generated 30 trials by transformation condition for the testing phase of the experiment, and 34 trials in each of the translation and elastic transformation conditions for the training phase. Trials presented to participants were selected randomly from this pool.

**Procedure.** The task was introduced by the same two characters also featured in Experiment 1. First, in a familiarization phase, the participant watched the two characters play a same-different game on colored disks and photographs. The characters sometimes agreed in their judgments and sometimes disagreed. These disagreements were included to encourage participants to express their own opinion.

Next, participants entered a training phase, and were told that they would now play the same/different game based on shape. The training phase showed trials from our two extreme conditions: translation and elastic transformation. First, participants saw two demonstration trials performed by the two characters of the game: a translation trial associated with the response “same shape” and an elastic transformation trial associated with the response “different shape”. Then, participants performed blocks of four training trials (two translation trials and two elastic transformation trials). The two characters gave their opinion after each participant’s answer, always stating that the forms were same in shape in translation trials, and different in shape in elastic transformation trials. Participants progressed to the testing phase once they had given the reinforced answers in all the trials of a training block, or eight training blocks had been presented. Across groups, only 20 included participants needed more than one training block to reach the criterion: 17 participants needed two training blocks (3 Preschoolers, 2 School Children, 3 Preteenagers, 5 Teenagers and 4 Adults) and 3 participants needed three blocks (1 Preschooler, 1 School Child and 1 Adult).

Lastly, the testing phase presented five trials for each of the six transformation conditions (translation, rotation, similitude, affine transformation, projection, elastic transformation). No feedback was provided during the testing phase. The task was structured in blocks of six trials (one per transformation condition) to even the presentation of the conditions throughout the duration of the task. Most participants performed all 30 test trials, except for 1 Preschooler and 1 Teenager who performed 14 trials, and 1 Adult who performed 11 trials.

**Sample size rationale.** Experiment 2A again implemented a Sequential Bayes Factor design (2), with a minimum of 51 participants per group (based on an a-priori power analysis computed with G*Power (3) for a one-way ANOVA with 5 levels and a medium-sized effect of $f = 0.25$), and thresholds on Bayes Factors testing for differences in participants responses between each transformation and the next-level transformation (BF < ⅓ or > 3). To estimate Bayes Factors, we fitted a logistic Bayesian mixed model to participants’ answers (“same” or “different”) in each age group, with one fixed effect for Condition (six levels) and a random intercept by Participant, using the function stan_glmer from R package rstanarm. The models fitted were queried using R package emmeans to derive the contrasts of interest (translation vs. rotation, rotation vs. similitude, similitude vs. affine transformation, affine vs. projective transformation, projective vs. elastic transformation), and Bayes Factors were estimated using R package bayestestR for each of these contrasts. Stopping rule analyses were conducted starting from the day of preregistration, and then at the end of each testing day, to inform data collection for the next day. At the end of the project, we reproduced these analyses for our final samples [R 4.6.1 (4); packages used: rstanarm - version 2.32.2 (5), emmeans - version 2.0.4 (6), bayestestR - version 0.19.0 (7)]. The results are reported in Table S7.

**Main analyses of humans’ data.** All analyses were run in R 4.6.1 (4). First, we tested whether each geometry enters into participants’ definition of “shape”. To that aim, we computed Bayesian statistics testing whether each additional transformation leads to an increase of "different" responses. For each age group, participants’ answers (“same” or “different”) were fitted with a logistic Bayesian mixed model with one fixed effect for Condition (six levels), and a random term for Participant with random slopes by Condition and random correlations, using function brm from R package brms [version 2.23.0 (8)]. We defined weakly informative priors on model parameters, centered on chance performance (i.e., no change between consecutive conditions): a normal distribution centered on 0 for the model intercept and for fixed effects (Normal(0,3)), a half-Cauchy distribution (half-Cauchy(0,1)) for standard deviations of random effects, and a uniform distribution for correlations between random effects. We then used the function hypothesis from package brms to compute posterior evidence ratios for our contrasts of interest (translation vs. rotation, rotation vs. similitude, similitude vs. affine transformation, affine vs. projective transformation, projective vs. elastic transformation) (Table S9). Note that, since our priors are symmetric around chance for the hypotheses evaluated (prior evidence ratios = 1.0), Bayes Factors are equal to posterior evidence ratios for these hypotheses.

Second, to assess developmental effects, for each pair of adjacent transformation conditions we computed the differences in the percentage of “different” answers, and submitted these differences to an ANOVA with one between-participant variable for age group (five levels). Significant effects of age group were explored with pairwise comparisons of groups using R package emmeans [version 2.0.4 (6)], adjusted for multiple comparisons using Tukey’s Honestly Significant Difference (HSD) test. A detailed description of the results is provided in Table S11.

To describe the data at the individual level, we computed two global indices from a sigmoid function fitted to individual participants’ responses across conditions: Switching Interval and Switching Point. Each condition was assigned an integer value, from 1 (translation) to 6 (elastic transformation). The fit had three parameters: the Switching Point (amount of transformation corresponding to 50% “different” responses), the Switching Interval (inversely proportional to the slope at the Switching Point, corresponding to the number of transformation steps needed for participants to switch from 10% to 90% “different” responses), and a parameter representing the probability to be distracted and respond randomly (Equation 1). We applied a beta prior to the distraction parameter (mean = 1, variance = 5), and uniform priors to Switching Points and Switching Intervals. The fit was done by minimizing the posterior likelihood of the observed distribution.

$$P("different") = P_{dist} * 0.5 + (1 - P_{dist}) * \left( \frac{1}{1+\exp\left(-(Transf-SP)*2*\frac{\log(9)}{SI}\right)} \right) \quad \text{(Equation 1)}$$

$P_{dist}$: probability of being distracted and responding randomly

$Transf$: transformation condition, from 1 = translation to 6 = elastic transformation

$SP$: Switching Point

$SI$: Switching Interval

We first used the Switching Interval to assess whether some age groups performed at chance in our experiment (non pre-registered). Indeed, if participants respond at chance, they should not modulate their responses across conditions, which should translate into a large value of SI. We generated simulated responses to evaluate the SI value associated with chance performance (N=10,000). These simulated responses were forced to be always “same” in the translation condition and “different” in the elastic condition, according to the training received by our participants. They were random (50% different) in all other conditions. As presented in Table S16, Wilcoxon signed-rank tests were used to compare the SIs to the median SI in the chance simulations (chance SI = 6.4). Note that the procedure estimating Switching Intervals and Switching Points yielded some very large values, hence the choice of a non-parametric test here.

We also performed analyses comparing Switching Intervals and Switching Points across groups (preregistered as exploratory analyses). Again, these analyses could not be performed with classic parametric tests due to some very large SI and SP values, so we deviated from the preregistered plan and performed non-parametric analyses. We first used Kruskal-Wallis tests to assess age group effects on Switching Intervals and on Switching Points. Then, we followed up on significant effects with pairwise comparisons of age groups, again using Kruskal-Wallist tests, with $p$ values adjusted for multiple comparisons using Holm’s method. A detailed description of the results is provided in Table S15.

**Additional analyses using parametric tests.** To verify the robustness of the results of these non-parametric analyses, we also applied the parametric tests planned in our preregistration, after removing outlier values from the data. Outlier values for Switching Intervals and Switching Points were identified using Rosner’s generalized extreme Studentized deviate test. The Rosner test procedure first estimates a maximum number of potential outliers based on the 25th and 75th quantiles (data points lying outside [Q25-1.5*(Q75-Q25), Q75+1.5*(Q75-Q25)]). The test is then performed with this maximum number of outliers as input [function rosnerTest, R package EnvStats - version 3.1.0 (9)]. This procedure identified 17 outliers in Switching Point and/or Switching Interval (14 Preschoolers, 2 School Children, 1 Preteenager).

First, we compared the Switching Intervals of each age group to the Switching Interval expected by chance, using this time Student’s t tests. Next, to assess age group effects on Switching Intervals and Switching Points, we conducted two ANOVAs with one between-participant variable for Age group (five levels), and followed up on significant effects with pairwise group comparisons [R package emmeans - version 2.0.4 (6)], adjusted for multiple comparisons using Tukey’s HSD (Honestly Significant Difference) test. The results of the parametric analyses, detailed in Tables S19 and S20, reproduce the results of the non-parametric analyses reported in the main text.

As the use of discrete age groups may have masked developments occurring at finer time scales, we also fitted a piecewise linear regression model by age on participants’ Switching Points and Switching Intervals. Again, outlier values were excluded from this analysis. The piecewise regression models considered were constrained in two ways: the breakpoints had to occur at the same ages for Switching Points and Switching Intervals, and the last segment had to be flat (slope = 0) on both measures, indicating that the developmental process had reached a plateau. The formulae for piecewise regressions were inspired by the methods used in the R package segmented (10, 11). The fit process minimized the sum of the posterior log-likelihoods of the two observed distributions. We fitted models with 0 to 5 breakpoints and selected the best model according to Bayesian Information Criterion. Figure S1 reports BICs for all models, as well as detailed statistics for the 2-breakpoint model, which was selected based on BIC. For this final model, confidence intervals were computed by bootstrap [10,000 samples; R package boot - version 1.3-32 (12)].

**Additional analysis on the participants who used fixed response criteria.** When participants fluctuate across geometries in their responses, this may affect the estimation of their Switching Points. To further verify the robustness of our results on Switching Points, we conducted a last round of additional analyses focused on the participants who used fixed response criteria (i.e., Switching Interval < 1). Again, we looked at developmental effects on Switching Points in an ANOVA with one between-participant variable for Age group (five levels). Significant effects of Age group were followed up with pairwise group comparisons [R package emmeans - version 2.0.4 (6)], adjusted for multiple comparisons using Tukey’s HSD (Honestly Significant Difference) test. Data visualisation and a detailed description of the results are provided in Figure S3.

**CORnet-S.** To simulate responses from CORnet-S in our same/different task, we presented the images forming each trial of our experiment to the model, and calculated the variance (L2 norm) of activations in CORnet’s IT layer. Then, we categorized the trial as “same” or “different” by comparing this variance value to a threshold. We assumed that the threshold should be larger than the average variance observed for translation training trials and smaller than the average variance observed for elastic transformation training trials. We ran 10,000 simulations, each using a different threshold value drawn at random from this interval, and generated a response to each trial for each simulation. Following the analyses performed on human data, we then computed the difference in the percentage of “different” responses for all pairs of adjacent transformation conditions. The values reported in the main text average over the 10,000 simulations. Pearson’s one-tailed correlations were used to compare the differences in percentage of “different” responses between the network and each age group. The results are reported in Table S13.

**Data and Code availability.** The datasets and analysis scripts supporting our findings are available online (https://nuage.u-paris-sciences.fr/index.php/s/rzqmowSrJmx4nic)[4]. Note that some information cannot be shared for confidentiality reasons, as per our IRB agreement (e.g., exact testing dates). Experimental materials are available from the corresponding authors upon request.

[4] For the purpose of reviewing, these files were posted on our institution’s servers. We intend to move them to a public repository (Zenodo) when the manuscript is published.

#### Experiment 2B (Replication Experiment)

Experiment 2B was identical to Experiment 2A, except in the aspects detailed below.

**Pre-registration.** The study was pre-registered on May 11th 2022 (https://osf.io/693cr), before data analysis. A list of all the revisions made to the preregistered plans and their rationale is available in Table S6.

**Participants.** Most participants were tested in science museums in Fall 2021 and Spring 2022, except for 19 participants tested in the lab in Winter 2021-2022 and Spring 2022. The experiment included 671 participants across five age groups: 128 3- to 5-year-olds (“Preschoolers”; 65 girls and 63 boys, mean age 4.81 years, range 3.08-5.98 years, exact age unknown for 5 participants), 127 6- to 8-year-olds (“School Children”; 68 girls and 59 boys, mean age 7.61 years, range 6.00-8.99 years), 199 9- to 12-year-olds (“Preteenagers”; 95 girls and 104 boys, mean age 10.93 years, range 9.01-12.99 years, exact age unknown for 9 participants), 72 13- to 17-year-olds (“Teenagers”; 36 girls and 36 boys, mean age 14.84 years, range 13.01-17.84 years, exact age unknown for 1 participant), and 145 Adults (86 women and 59 men, mean age 39.85 years, range 18.14-81.24 years, exact age unknown for 5 participants). An additional 55 participants were excluded, because their age group was unclear (3 participants), they were too old for their grade (1 Preschooler, 2 Preteenagers, 7 Teenagers), they were neuroatypical (1 Preschooler, 1 School Child, 3 Preteenagers, 3 Teenagers, 2 Adults), they had audition problems (1 School Child), someone interfered with their responses (6 Preschoolers, 1 School child, 1 Preteenager, 1 Teenager, 2 Adults), they were not fluent in French (2 Preschoolers, 2 School Children, 6 Preteenagers, 1 Teenager, 2 Adults), or they quit the experiment before entering the test phase (7 Preschoolers). Lastly, we planned to exclude trials that were responded too quickly (Response Time < 50ms), but no test trial needed to be excluded for this reason.

**Displays and Procedure.** The task was the same as Experiment 2A, except that we omitted the familiarization phase with colored circles and photographs. Across groups, 53 participants needed more than one block to reach the training criterion: 43 participants needed two blocks (18 Preschoolers, 7 School Children, 15 Preteenagers and 3 Adults), 4 participants needed three blocks (2 Preschoolers, 1 School child and 1 Preteenager), 5 Preschoolers needed four blocks and 1 Preschooler needed five blocks. Most participants performed all 30 test trials, except for 10 Preschoolers who performed 7 to 28 test trials.

**Sample size rationale.** Again, Experiment 2B implemented a Sequential Bayes Factor Design (2). We set the minimal sample size to 58 participants per group (as in Experiment 2A), but used slightly stronger thresholds on Bayes Factors (BF < ⅕ or > 5). The Bayes Factor stopping rule analyses were conducted at the end of any scheduled testing period at the museum, starting from the date of preregistration - since this experiment was the last experiment in our series, there was no need to check the stopping rule after each testing day. The minimal sample size and Bayes Factor thresholds were met on the first attempt. At the end of the project, we reproduced the stopping rule Bayes Factor analysis [R 4.6.1 (4); packages used: rstanarm - version 2.32.2 (5), emmeans - version 2.0.4 (6), bayestestR - version 0.19.0 (7)]. These results are reported in table S8.

**Detailed results**. Data was analyzed using the same methods as Experiment 2A. Detailed results can be found in Tables S10, S12, S14, S17, S18, S21, S22 and Figures S2 and S4. Contrary to Experiment 2A, the analysis of Switching Points and Switching Intervals was pre-registered as a primary analysis, rather than an exploratory analysis.

Again, some analyses of participants’ Switching Points and Switching Intervals were performed after excluding outliers detected by Rosner’s generalized extreme Studentized deviate test. The test identified 22 outliers in Experiment 2B (21 Preschoolers and 1 Preteenager).

### Comparison of Experiments 2A and 2B

In addition to the analyses reported in our main text, some analyses were pre-registered to compare the findings of Experiment 2A and 2B and check whether removing the familiarization phase had any effect on responses.

We pooled together the data of the two experiments and conducted an ANOVA on the difference in percentage of “different” answers in pairs of adjacent transformation conditions (two between-participant variables for Age group and Experiment, one within-participant variable for Pair of adjacent geometric conditions, hereafter referred to as “Geometry”). Any significant interaction involving Experiment was explored by computing simple contrasts across the two experiments for the variables identified in the interaction, with $p$-values adjusted using Holm’s method.

We also conducted analyses to compare Switching Intervals and Switching Points across experiments. We used two different approaches to do so, as in the separate analyses of Experiments 2A and 2B. First, we conducted non-parametric analyses using Scheirer-Ray-Hare tests, with 2 between-participant variables for Age group and Experiment. Significant interactions between Age group and Experiment were explored by comparing SIs or SPs across experiments by age group using Kruskal-Wallis tests, with $p$-values adjusted using Holm’s method.

Second, we also applied parametric analyses, after removing participants identified as outliers for Switching Interval or Switching Point according to Rosner’s generalized extreme Studentized deviate test (38 outliers; 34 Preschoolers, 2 School Children, 2 Preteenagers). We performed two-way ANOVAs with two between-participant variables for Age group and Experiment, and used R package emmeans [version 2.0.4 (6)] to explore significant interactions, computing simple contrasts by group with $p$ values adjusted using Holm’s method.

These analyses identified small but significant differences, with perhaps slightly higher Switching Points in Experiment 2B, and participants relying slightly more on Unscaled Euclidean geometry (especially Adults) in Experiment 2B. A detailed description of the results is provided in Tables S23 to S25.

### Tables and Figures

#### Table S6. Experiments 2A and 2B - Deviations from the preregistered plans.

| # | Experiment | Timing | Description and Rationale |
|---|---|---|---|
| 1 | 2A | During data collection | ***Additional participants tested in the lab***<br>When we pre-registered the study, we forgot to mention that some participants (N = 11) had already been tested in the lab in addition to museum testing. |
| 2 | 2A and 2B | Before data access | ***Missing or unclear demographic data***<br>Our pre-registration didn’t include some cases we encountered while collecting the data:<br>- For some participants, their **declared age did not match the date of birth provided**. A tolerance of 1 month was allowed for children who over- or underestimated their age, and a tolerance of 1 year for adults. If the difference exceeded the tolerance, we removed the date of birth and used the declared age plus 6 months in our analyses, except if the difference resulted in a switch of age group (see exclusion criteria below). We also used declared age when the date of birth reported was incomplete.<br>- **Some children were too young for their grade** (more than one year ahead). Unless the experimenter made an explicit note about the child’s unusual grade level, we removed school grade since it may be a typo. |
| 2 | 2A | Before data access | ***Additional exclusion criteria***<br>Our pre-registered exclusion criteria didn’t include some cases we encountered while collecting the data:<br>- **Participants with non-corrected visual impairments** were excluded, to avoid potential differences in responses due to sensory impairments.<br>- We excluded **participants who were not fluent in French** (our testing language), whether they had been tested in French or in another language.<br>- Since most of our main analyses were based on age groups, we excluded **participants whose declared age did not match the date of birth provided** if the difference exceeded the tolerance defined above and this resulted in a switch of age group.<br>- **Some children were too old for the school grade they reported.** We excluded them because this may indicate that these children suffered from learning impairments. A 3-month tolerance was applied to take into account the case of children delayed at the start of school. |
| 3 | 2B | Before data access | ***Additional exclusion criteria***<br>Additional exclusion criteria were pre-registered for Experiment 2B compared to experiment 2A. Still, we encountered unexpected cases, and thus expanded the list of exclusion criteria as follows:<br>- **participants with non-corrected auditory impairments**,<br>- **participants who were not fluent in French.** |
| 4 | 2A and 2B | After data access | ***Using a full random structure in the Bayesian mixed models used to make inferences from Bayes Factors***<br>We used Bayes Factors to compare participants’ performance between adjacent geometric conditions, both to apply our stopping rule and to make inferences about participants’ definition of “shape”. Due to limited time and reduced computing power, the analyses informing the stopping rule were conducted with mixed models that only included a simple random intercept by Participant, implemented in R package rstanarm. At the end of the project, and while we had only pre-registered the analyses based on this simpler model, we decided to conduct analyses using a more complex mixed model, including random slopes by Condition and random correlations. Due to fitting issues, we switched to R package brms for this final analysis. |
| 5 | 2A and 2B | After data access | ***Analyses on Switching Intervals and Switching Points***<br>We planned to conduct ANOVAs and Tukey-adjusted follow-up pairwise comparisons to investigate the effects of Age group on Switching Interval and Switching Point. However, for some participants, the values of the SIs or SPs estimated were extremely large. Hence, parametric analyses were not appropriate. Our final analyses implement two different approaches to address this issue. In the analyses reported in the main text, we turned to non-parametric tests (Kruskal-Wallis tests). As an additional approach, we also conducted |

| # | Experiment | Timing | Description and Rationale |
| --- | --- | --- | --- |
| | | | analyses with the preregistered parametric tests on a subset of our data, after exclusion of outliers. The same approaches were used to compare Switching Intervals and Switching Points across experiments. |
| 6 | 2A and 2B | After results known | ***Additional analysis to compare participants’ Switching Intervals to chance***<br>We wanted to provide statistical evidence that our participants did not respond at chance in our task. To that avail, we used simulations to compute the value of Switching Interval expected for chance responses, and conducted analyses to compare participants’ Switching Intervals to this chance level. |
| 7 | 2A and 2B | After results known | ***Additional analysis of Switching Points for the participants who used fixed response criteria***<br>To further assess the robustness of the developmental changes in Switching Points observed in our main analyses, we conducted an additional analysis restricted to the Switching Points of participants who used fixed response criteria (Switching Interval $< 1$). This analysis used parametric tests, as the dataset did not contain outlier values. |
| 8 | 2A and 2B | After results known | ***Additional analysis to compare humans’ and CORnet-S’s performance***<br>The preregistration only covered the analyses of human data. However, over the past few years, it has become common to compare humans’ and neural models’ performance in the geometric cognition literature. We thus decided to feed our stimuli to CORnet-S, the network most commonly used in this literature. |
| 9 | 2A and 2B | After results known | ***Exploratory analyses not conducted***<br>Some exploratory analyses were planned but we didn’t perform them (analyses of the responses based on participants’ school level, analyses of response times). |

**Table S7. Experiment 2A - Bayes Factors comparing responses in pairs of adjacent transformation conditions within each age group, computed to apply stopping rules.** We fitted a Bayesian mixed model to participants’ answers (“same” or “different) in each age group, with one fixed effect for Condition (six levels: translation, rotation, similitude, affine transformation, projective transformation, elastic transformation) and a random intercept for Participant. The model used the default priors from R package rstanarm (weakly informative priors). Preschoolers: $N = 59$; School Children: $N = 64$; Preteenagers: $N = 64$; Teenagers: $N = 70$; Adults: $N = 89$.

| Age group | **rotation - translation** (Identity geometry) | **similitude - rotation** (Scaled Euclidean geometry) | **affine transf. - similitude** (Unscaled Euclidean geometry) | **projective transf. - affine transf.** (Affine geometry) | **elastic transf. - projective transf.** (Projective geometry) |
| --- | --- | --- | --- | --- | --- |
| Preschoolers (3-5yo) | $BF > 100$ | $BF = 33.80$ | $BF > 100$ | $BF > 100$ | $BF > 100$ |
| School Children (6-8yo) | $BF > 100$ | $BF > 100$ | $BF > 100$ | $BF > 100$ | $BF = 4.26$ |
| Preteenagers (9-12yo) | $BF > 100$ | $BF > 100$ | $BF > 100$ | $BF > 100$ | $BF = 14.33$ |
| Teeenagers (13-17yo) | $BF = 10.47$ | $BF > 100$ | $BF > 100$ | $BF > 100$ | $BF > 100$ |
| Adults | $BF = 75.89$ | $BF > 100$ | $BF > 100$ | $BF > 100$ | $BF = 72.80$ |

**Table S8. Experiment 2B - Bayes Factors comparing responses in pairs of adjacent conditions within each age group, computed to apply stopping rules.** We fitted a Bayesian mixed model to participants’ answers (“same” or “different) in each age group, with one fixed effect for Condition (six levels: translation, rotation, similitude, affine transformation, projective transformation, elastic transformation) and a random intercept for Participant. The model used the default priors from R package rstanarm (weakly informative priors). Preschoolers: $N = 128$; School Children: $N = 127$; Preteenagers: $N = 199$; Teenagers: $N = 72$; Adults: $N = 145$.

| **Age group** | **rotation - translation** (Identity geometry) | **similitude - rotation** (Scaled Euclidean geometry) | **affine transf. - similitude** (Unscaled Euclidean geometry) | **projective transf. - affine transf.** (Affine geometry) | **elastic transf. - projective transf.** (Projective geometry) |
| --- | --- | --- | --- | --- | --- |
| Preschoolers (3-5yo) | $BF > 100$ | $BF > 100$ | $BF > 100$ | $BF > 100$ | $BF > 100$ |
| School Children (6-8yo) | $BF > 100$ | $BF > 100$ | $BF > 100$ | $BF > 100$ | $BF > 100$ |
| Preteenagers (9-12yo) | $BF > 100$ | $BF > 100$ | $BF > 100$ | $BF > 100$ | $BF > 100$ |
| Teeenagers (13-17yo) | $BF = 35.23$ | $BF > 100$ | $BF > 100$ | $BF > 100$ | $BF > 100$ |
| Adults | $BF > 100$ | $BF > 100$ | $BF > 100$ | $BF > 100$ | $BF > 100$ |

**Table S9. Experiment 2A - Bayes Factors comparing responses in pairs of adjacent conditions within each age group, computed to determine which geometries enter into participants’ definition of “shape”.** We fitted a Bayesian mixed model to participants’ answers (“same” or “different”) in each age group, with one fixed effect for Condition (six levels: translation, rotation, similitude, affine transformation, projective transformation, elastic transformation), and a random term by Participant with random slopes by Condition and random correlations. The model used a normal prior centered on 0 for fixed effects (Normal(0,3)), a half-Cauchy prior for standard deviations of random effects (Cauchy(0,1)), and a uniform prior for correlations between random effects. Preschoolers: $N = 59$; School Children: $N = 64$; Preteenagers: $N = 64$; Teenagers: $N = 70$; Adults: $N = 89$.

| Age group | **rotation - translation** (Identity geometry) | **similitude - rotation** (Scaled Euclidean geometry) | **affine transf. - similitude** (Unscaled Euclidean geometry) | **projective transf. - affine transf.** (Affine geometry) | **elastic transf. - projective transf.** (Projective geometry) |
| --- | --- | --- | --- | --- | --- |
| Preschoolers (3-5yo) | $BF > 100$ | $BF > 100$ | $BF > 100$ | $BF > 100$ | $BF > 100$ |
| School Children (6-8yo) | $BF = 49.63$ | $BF > 100$ | $BF > 100$ | $BF > 100$ | $BF = 50.28$ |
| Preteenagers (9-12yo) | $BF = 3.43$ | $BF > 100$ | $BF > 100$ | $BF > 100$ | $BF = 37.10$ |
| Teeenagers (13-17yo) | $BF = 0.12$ | $BF > 100$ | $BF > 100$ | $BF > 100$ | $BF > 100$ |
| Adults | $BF = 0.77$ | $BF > 100$ | $BF > 100$ | $BF > 100$ | $BF > 100$ |

**Table S10. Experiment 2B - Bayes Factors comparing responses in pairs of adjacent transformation conditions within each age group, computed to determine which geometries enter into participants’ definition of “shape”.** We fitted a Bayesian mixed model to participants’ answers (“same” or “different”) in each age group, with one fixed effect for Condition (six levels: translation, rotation, similitude, affine transformation, projective transformation, elastic transformation), and a random term for Participant with random slopes by Condition and random correlations. The model used a normal prior centered on 0 for fixed effects (Normal(0,3)), a half-Cauchy prior for standard deviations of random effects (Cauchy(0,1)), and a uniform prior for correlations between random effects. Preschoolers: $N = 128$; School Children: $N = 127$; Preteenagers: $N = 199$; Teenagers: $N = 72$; Adults: $N = 145$.

| Age group | **rotation - translation** (Identity geometry) | **similitude - rotation** (Scaled Euclidean geometry) | **affine transf. - similitude** (Unscaled Euclidean geometry) | **projective transf. - affine transf.** (Affine geometry) | **elastic transf. - projective transf.** (Projective geometry) |
| --- | --- | --- | --- | --- | --- |
| Preschoolers (3-5yo) | $BF > 100$ | $BF > 100$ | $BF > 100$ | $BF > 100$ | $BF > 100$ |
| School Children (6-8yo) | $BF > 100$ | $BF > 100$ | $BF > 100$ | $BF > 100$ | $BF = 43.44$ |
| Preteenagers (9-12yo) | $BF = 57.82$ | $BF > 100$ | $BF > 100$ | $BF > 100$ | $BF = 34.09$ |
| Teeenagers (13-17yo) | $BF = 1.53$ | $BF = 5.34$ | $BF > 100$ | $BF > 100$ | $BF > 100$ |
| Adults | $BF = 94.24$ | $BF = 39.40$ | $BF > 100$ | $BF > 100$ | $BF = 8.90$ |

**Table S11. Experiment 2A - Age group effects on the differences in percentage of “different” answers between pairs of adjacent transformation conditions.** Main effects of Age group were tested in ANOVAs conducted for each pair of adjacent conditions, with one between-subject variable for Age group (five levels: Preschoolers, School Children, Preteenagers, Teenagers, Adults). Estimated marginal means and 95% confidence intervals are reported in the upper part of the table. Significant effects of Age group were followed up with pairwise comparisons, adjusted for multiple comparisons using Tukey’s HSD test (lower part of the tables). Preschoolers: $N = 59$; School Children: $N = 64$; Preteenagers: $N = 64$; Teenagers: $N = 70$; Adults: $N = 89$. * : $p < .05$; ** : $p < .01$; *** : $p < .001$.

| Age group | **rotation - translation** (Identity geometry) | **similitude - rotation** (Scaled Euclidean geometry) | **affine transf. - similitude** (Unscaled Euclidean geometry) | **projective transf. - affine transf.** (Affine geometry) | **elastic transf. - projective transf.** (Projective geometry) |
| --- | --- | --- | --- | --- | --- |
| Preschoolers | 15.4% [8.7, 22.0] | 14.4% [5.7, 23.2] | 20.2% [11.8, 28.5] | 17.5% [10.7, 24.2] | 15.4% [11.5, 19.3] |
| School Children | 25.0% [18.6, 31.4] | 25.3% [16.9, 33.7] | 25.9% [17.9, 34.0] | 12.8% [6.3, 19.3] | 4.7% [0.9, 8.5] |
| Preteenagers | 17.2% [10.8, 23.5] | 25.0% [16.6, 33.4] | 40.9% [32.9, 49.0] | 10.3% [3.8, 16.8] | 3.4% [-0.3, 7.2] |
| Teenagers | 3.7% [-2.4, 9.8] | 20.0% [12.0, 28.0] | 44.0% [36.3, 51.7] | 24.0% [17.8, 30.2] | 6.0% [2.4, 9.6] |
| Adults | 4.3% [-1.1, 9.7] | 28.1% [21.0, 35.2] | 38.9% [32.1, 45.7] | 24.3% [18.7, 29.8] | 3.4% [0.2, 6.6] |
| **Main effect of age group** | $F(4,341) = 8.71$, $p < .001$ *** $\eta^2 = .09$ | $F(4,341) = 1.69$, $p = .15$ $\eta^2 = .02$ | $F(4,341) = 6.45$, $p < .001$ *** $\eta^2 = .07$ | $F(4,341) = 4.10$, $p = .003$ ** $\eta^2 = .05$ | $F(4,341) = 6.79$, $p < .001$ *** $\eta^2 = .07$ |
| School Children – Preschoolers | $t(341) = 2.06$, $p_{corr} = .24$ | - | $t(341) = 0.98$, $p_{corr} = .86$ | $t(341) = -0.97$, $p_{corr} = .87$ | $t(341) = -3.88$, $p_{corr} = .001$ ** |
| Preteenagers – Preschoolers | $t(341) = 0.39$, $p_{corr} = 1.00$ | - | $t(341) = 3.53$, $p_{corr} = .004$ ** | $t(341) = -1.50$, $p_{corr} = .57$ | $t(341) = -4.34$, $p_{corr} < .001$ *** |
| Teenagers – Preschoolers | $t(341) = -2.55$, $p_{corr} = .082$ | - | $t(341) = 4.13$, $p_{corr} < .001$ *** | $t(341) = 1.40$, $p_{corr} = .63$ | $t(341) = -3.48$, $p_{corr} = .005$ ** |
| Adults – Preschoolers | $t(341) = -2.56$, $p_{corr} = .081$ | - | $t(341) = 3.42$, $p_{corr} = .006$ ** | $t(341) = 1.53$, $p_{corr} = .54$ | $t(341) = -4.69$, $p_{corr} < .001$ *** |
| Preteenagers – School Children | $t(341) = -1.71$, $p_{corr} = .43$ | - | $t(341) = 2.60$, $p_{corr} = .072$ | $t(341) = -0.53$, $p_{corr} = .98$ | $t(341) = -0.46$, $p_{corr} = .99$ |
| Teenagers – School Children | $t(341) = -4.76$, $p_{corr} < .001$ *** | - | $t(341) = 3.20$, $p_{corr} = .013$ * | $t(341) = 2.44$, $p_{corr} = .11$ | $t(341) = 0.50$, $p_{corr} = .99$ |
| Adults – School children | $t(341) = -4.89$, $p_{corr} < .001$ *** | - | $t(341) = 2.42$, $p_{corr} = .11$ | $t(341) = 2.64$, $p_{corr} = .066$ | $t(341) = -0.53$, $p_{corr} = .98$ |
| Teenagers – Preteenagers | $t(341) = -3.01$, $p_{corr} = .023$ * | - | $t(341) = 0.54$, $p_{corr} = .98$ | $t(341) = 2.99$, $p_{corr} = .025$ * | $t(341) = 0.97$, $p_{corr} = .87$ |
| Adults – Preteenagers | $t(341) = -3.05$, $p_{corr} = .021$ * | - | $t(341) = -0.39$, $p_{corr} = 1.00$ | $t(341) = 3.22$, $p_{corr} = .012$ * | $t(341) = -0.03$, $p_{corr} = 1.00$ |
| Adults – Teenagers | $t(341) = 0.13$, $p_{corr} = 1.00$ | - | $t(341) = -0.98$, $p_{corr} = .86$ | $t(341) = 0.06$, $p_{corr} = 1.00$ | $t(341) = -1.08$, $p_{corr} = .82$ |

**Table S12. Experiment 2B - Age group effects on the differences in percentage of “different” answers between pairs of adjacent transformation conditions.** Main effects of Age group were tested in ANOVAs conducted for each pair of adjacent conditions, with one between-subject variable for Age group (five levels: Preschoolers, School Children, Preteenagers, Teenagers, Adults). Estimated Marginal Means and 95% Confidence Intervals are reported in the upper part of the table. Significant effects of Age group were followed-up with pairwise comparisons adjusted for multiple comparisons using Tukey’s HSD test (reported in the lower part of the table). Preschoolers: $N = 128$; School Children: $N = 127$; Preteenagers: $N = 199$; Teenagers: $N = 72$; Adults: $N = 145$. * : $p < .05$; ** : $p < .01$; *** : $p < .001$.

| Age group | **rotation - translation** (Identity geometry) | **similitude - rotation** (Scaled Euclidean geometry) | **affine transf. - similitude** (Unscaled Euclidean geometry) | **projective transf. - affine transf.** (Affine geometry) | **elastic transf. - projective transf.** (Projective geometry) |
| --- | --- | --- | --- | --- | --- |
| Preschoolers | 17.9% [13.7, 22.1] | 13.6% [8.0, 19.2] | 22.7% [17.4, 28.1] | 14.9% [10.5, 19.3] | 13.2% [10.5, 15.9] |
| School Children | 25.4% [21.1, 29.6] | 22.4% [16.7, 28.0] | 25.4% [20.0, 30.7] | 18.0% [13.5, 22.4] | 5.5% [2.8, 8.2] |
| Preteenagers | 7.5% [4.2, 10.9] | 24.3% [19.8, 28.8] | 41.2% [36.9, 45.5] | 20.8% [17.3, 24.3] | 3.5% [1.4, 5.7] |
| Teenagers | 3.6% [-2.0, 9.2] | 11.1% [3.6, 18.6] | 57.5% [50.4, 64.6] | 22.8% [16.9, 28.6] | 4.4% [0.9, 8.0] |
| Adults | 4.0% [0.0, 8.0] | 16.8% [11.6, 22.1] | 53.5% [48.5, 58.5] | 21.1% [17.0, 25.2] | 3.7% [1.2, 6.2] |
| **Main effect of age group** | $F(4,666) = 19.24$, $p < .001$ *** $\eta^2 = .10$ | $F(4,666) = 3.84$, $p = .004$ ** $\eta^2 = .02$ | $F(4,666) = 29.88$, $p < .001$ *** $\eta^2 = .15$ | $F(4,666) = 1.76$, $p = .13$ $\eta^2 = .01$ | $F(4,666) = 9.36$, $p < .001$ *** $\eta^2 = .05$ |
| School Children – Preschoolers | $t(666) = 2.45$, $p_{corr} = .10$ | $t(666) = 2.17$, $p_{corr} = .19$ | $t(666) = 0.68$, $p_{corr} = .96$ | - | $t(666) = -4.00$, $p_{corr} < .001$ *** |
| Preteenagers – Preschoolers | $t(666) = -3.77$, $p_{corr} = .002$ ** | $t(666) = 2.94$, $p_{corr} = .028$ * | $t(666) = 5.29$, $p_{corr} < .001$ *** | - | $t(666) = -5.57$, $p_{corr} < .001$ *** |
| Teenagers – Preschoolers | $t(666) = -4.00$, $p_{corr} < .001$ *** | $t(666) = -0.52$, $p_{corr} = .99$ | $t(666) = 7.65$, $p_{corr} < .001$ *** | - | $t(666) = -3.88$, $p_{corr} = .001$ ** |
| Adults – Preschoolers | $t(666) = -4.73$, $p_{corr} < .001$ *** | $t(666) = 0.83$, $p_{corr} = .92$ | $t(666) = 8.23$, $p_{corr} < .001$ *** | - | $t(666) = -5.10$, $p_{corr} < .001$ *** |
| Preteenagers – School Children | $t(666) = -6.46$, $p_{corr} < .001$ *** | $t(666) = 0.54$, $p_{corr} = .98$ | $t(666) = 4.53$, $p_{corr} < .001$ *** | - | $t(666) = -1.15$, $p_{corr} = .78$ |
| Teenagers – School Children | $t(666) = -6.07$, $p_{corr} < .001$ *** | $t(666) = -2.37$, $p_{corr} = .13$ | $t(666) = 7.07$, $p_{corr} < .001$ *** | - | $t(666) = -0.47$, $p_{corr} = .99$ |
| Adults – School Children | $t(666) = -7.24$, $p_{corr} < .001$ *** | $t(666) = -1.41$, $p_{corr} = .62$ | $t(666) = 7.51$, $p_{corr} < .001$ *** | - | $t(666) = -0.96$, $p_{corr} = .87$ |
| Teenagers – Preteenagers | $t(666) = -1.18$, $p_{corr} = .77$ | $t(666) = -2.98$, $p_{corr} = .025$ * | $t(666) = 3.84$, $p_{corr} = .001$ ** | - | $t(666) = 0.44$, $p_{corr} = .99$ |
| Adults – Preteenagers | $t(666) = -1.33$, $p_{corr} = .67$ | $t(666) = -2.13$, $p_{corr} = .21$ | $t(666) = 3.66$, $p_{corr} = .003$ ** | - | $t(666) = 0.12$, $p_{corr} = 1.00$ |
| Adults – Teenagers | $t(666) = 0.11$, $p_{corr} = 1.00$ | $t(666) = 1.23$, $p_{corr} = .73$ | $t(666) = -0.90$, $p_{corr} = .90$ | - | $t(666) = -0.33$, $p_{corr} = 1.00$ |

**Table S13. Experiment 2A - Pearson's one-tailed correlations on differences in percentages of “different” answers between pairs of adjacent transformation conditions, comparing the responses of CORnet-S and each human age group.** CORnet-S’s responses were computed based on activations in the last convolutional layer (AdaptiveAvgPool2d-1 or “IT” layer). $N = 5$ trials per transformation condition for human participants, $N = 30$ for CORnet-S. Preschoolers: $N = 59$; School Children: $N = 64$; Preteenagers: $N = 64$; Teenagers: $N = 70$; Adults: $N = 89$. CI: confidence interval; *LL*: lower limit.

| Age group | $r$ | 95% CI (*LL*) | $t(3)$ | $p$ |
| --- | --- | --- | --- | --- |
| Preschoolers | -0.41 | -0.92 | -0.77 | .75 |
| School Children | -0.18 | -0.87 | -0.32 | .62 |
| Preteenagers | -0.56 | -0.95 | -1.16 | .84 |
| Teenagers | -0.80 | -0.98 | -2.32 | .95 |
| Adults | -0.88 | -0.99 | -3.17 | .97 |

**Table S14. Experiment 2B - Pearson's one-tailed correlations on differences in percentages of “different” answers between pairs of adjacent transformation conditions, comparing the responses of CORnet-S and each human age group.** CORnet-S’s responses were computed based on activations in the last convolutional layer (AdaptiveAvgPool2d-1 or “IT” layer). $N = 5$ trials per transformation condition for human participants, $N = 30$ for CORnet-S. Preschoolers: $N = 128$; School Children: $N = 127$; Preteenagers: $N = 199$; Teenagers: $N = 72$; Adults: $N = 145$. CI: confidence interval; *LL*: lower limit.

| Age group | $r$ | 95% CI (*LL*) | $t(3)$ | $p$ |
| --- | --- | --- | --- | --- |
| Preschoolers | -0.12 | -0.86 | -0.22 | .58 |
| School Children | -0.12 | -0.86 | -0.20 | .57 |
| Preteenagers | -0.80 | -0.98 | -2.31 | .95 |
| Teenagers | -0.64 | -0.96 | -1.43 | .88 |
| Adults | -0.71 | -0.97 | -1.75 | .91 |

**Table S15. Experiment 2A - Age group effects on Switching Intervals and Switching Points (non-parametric analyses, all participants).** Analyses were performed using Kruskal-Wallis tests. Medians and 95% confidence intervals from Wilcoxon signed-rank tests in each age group are reported in the upper part of the table. Significant effects of Age group were explored with pairwise comparisons between groups, adjusted for multiple comparisons using Holm’s method (lower part of the table). Preschoolers: $N = 59$; School Children: $N = 64$; Preteenagers: $N = 64$; Teenagers: $N = 70$; Adults: $N = 89$. * : $p < .05$; ** : $p < .01$; *** : $p < .001$.

| Age group | Switching Interval | Switching Point |
|---|---|---|
| Preschoolers | 3.2 [2.4, 4.5] | 3.6 [3.3, 3.9] |
| School Children | 1.2 [0.8, 1.6] | 2.9 [2.6, 3.2] |
| Preteenagers | 0.9 [0.5, 1.2] | 3.1 [2.9, 3.3] |
| Teenagers | 0.9 [0.4, 1.0] | 3.7 [3.5, 3.9] |
| Adults | 0.6 [0.3, 0.9] | 3.5 [3.4, 3.7] |
| **Main effect of age group** | $\chi^2(4,346) = 57.66$, $p < .001$ *** | $\chi^2(4,346) = 28.84$, $p < .001$ *** |
| Preschoolers vs. School Children | $\chi^2(1,123) = 20.72$, $p_{corr} < .001$ *** | $\chi^2(1,123) = 9.95$, $p_{corr} = .011$ * |
| Preschoolers vs. Preteenagers | $\chi^2(1,123) = 30.57$, $p_{corr} < .001$ *** | $\chi^2(1,123) = 8.36$, $p_{corr} = .020$ * |
| Preschoolers vs. Teenagers | $\chi^2(1,129) = 40.85$, $p_{corr} < .001$ *** | $\chi^2(1,129) = 0.04$, $p_{corr} = 1.00$ |
| Preschoolers vs. Adults | $\chi^2(1,148) = 47.41$, $p_{corr} < .001$ *** | $\chi^2(1,148) = 0.61$, $p_{corr} = 1.00$ |
| School Children vs. Preteenagers | $\chi^2(1,128) = 0.77$, $p_{corr} = 1.00$ | $\chi^2(1,128) = 0.67$, $p_{corr} = 1.00$ |
| School Children vs. Teenagers | $\chi^2(1,134) = 2.91$, $p_{corr} = .44$ | $\chi^2(1,134) = 16.35$, $p_{corr} < .001$ *** |
| School Children vs. Adults | $\chi^2(1,153) = 3.46$, $p_{corr} = .38$ | $\chi^2(1,153) = 11.71$, $p_{corr} = .005$ ** |
| Preteenagers vs. Teenagers | $\chi^2(1,134) = 0.72$, $p_{corr} = 1.00$ | $\chi^2(1,134) = 14.91$, $p_{corr} = .001$ ** |
| Preteenagers vs. Adults | $\chi^2(1,153) = 0.91$, $p_{corr} = 1.00$ | $\chi^2(1,153) = 8.62$, $p_{corr} = .020$ * |
| Teenagers vs. Adults | $\chi^2(1,159) = 0.06$, $p_{corr} = 1.00$ | $\chi^2(1,159) = 1.74$, $p_{corr} = .75$ |

**Table S16. Experiment 2A - Comparison of participants’ Switching Intervals to chance level in each age group (non-parametric tests, all participants).** We used Wilcoxon signed-rank tests by group against chance (i.e., the median Switching Interval for simulated chance responses, SI = 6.4). Note that, by design, larger Switching Intervals reflect lower performance. Hence, negative statistics in these tests should be interpreted as evidence for above chance performance. Preschoolers: $N = 59$; School Children: $N = 64$; Preteenagers: $N = 64$; Teenagers: $N = 70$; Adults: $N = 89$. ** : $p < .01$; *** : $p < .001$.

| | Preschoolers | School Children | Preteenagers | Teenagers | Adults |
|---|---|---|---|---|---|
| **Switching Intervals vs. chance level** | $V = 467$<br>$Z = -3.16$, $p = .002$ ** | $V = 64$<br>$Z = -6.53$, $p < .001$ *** | $V = 1$<br>$Z = -6.95$, $p < .001$ *** | $V = 0$<br>$Z = -7.27$, $p < .001$ *** | $V = 0$<br>$Z = -8.20$, $p < .001$ *** |

**Table S17. Experiment 2B - Age group effects on Switching Intervals and Switching Points (non-parametric tests, all participants).** Analyses were performed using Kruskal-Wallis tests. Medians and 95% confidence intervals from Wilcoxon signed-rank tests in each age group are reported in the upper part of the table. Significant effects of Age group were explored with pairwise comparisons between groups, adjusted for multiple comparisons using Holm’s method (lower part of the table). Preschoolers: $N = 128$; School Children: $N = 127$; Preteenagers: $N = 199$; Teenagers: $N = 72$; Adults: $N = 145$. * : $p < .05$; ** : $p < .01$; *** : $p < .001$.

| Age group | Switching Interval | Switching Point |
| --- | --- | --- |
| Preschoolers | 2.7 [2.3, 3.3] | 3.5 [3.3, 3.8] |
| School Children | 1.3 [1.0, 1.5] | 3.0 [2.8, 3.2] |
| Preteenagers | 1.0 [0.9, 1.1] | 3.4 [3.3, 3.5] |
| Teenagers | 0.5 [0.4, 0.9] | 3.8 [3.6, 3.9] |
| Adults | 0.4 [0.3, 0.9] | 3.7 [3.6, 3.9] |
| **Main effect of age group** | $\chi^2(4,671) = 106.50$, $p < .001$ *** | $\chi^2(4,671) = 29.59$, $p < .001$ *** |
| Preschoolers vs. School Children | $\chi^2(1,255) = 31.30$, $p_{corr} < .001$ *** | $\chi^2(1,255) = 9.02$, $p_{corr} = .021$ * |
| Preschoolers vs. Preteenagers | $\chi^2(1,327) = 52.92$, $p_{corr} < .001$ *** | $\chi^2(1,327) = 1.44$, $p_{corr} = .92$ |
| Preschoolers vs. Teenagers | $\chi^2(1,200) = 49.40$, $p_{corr} < .001$ *** | $\chi^2(1,200) = 1.10$, $p_{corr} = .92$ |
| Preschoolers vs. Adults | $\chi^2(1,273) = 80.43$, $p_{corr} < .001$ *** | $\chi^2(1,273) = 0.46$, $p_{corr} = .99$ |
| School Children vs. Preteenagers | $\chi^2(1,326) = 2.16$, $p_{corr} = .28$ | $\chi^2(1,326) = 8.77$, $p_{corr} = .021$ * |
| School Children vs. Teenagers | $\chi^2(1,199) = 11.50$, $p_{corr} = .003$ ** | $\chi^2(1,199) = 18.97$, $p_{corr} < .001$ *** |
| School Children vs. Adults | $\chi^2(1,272) = 20.02$, $p_{corr} < .001$ *** | $\chi^2(1,272) = 22.20$, $p_{corr} < .001$ *** |
| Preteenagers vs. Teenagers | $\chi^2(1,271) = 5.63$, $p_{corr} = .053$ | $\chi^2(1,271) = 7.08$, $p_{corr} = .047$ * |
| Preteenagers vs. Adults | $\chi^2(1,344) = 12.95$, $p_{corr} = .002$ ** | $\chi^2(1,344) = 6.37$, $p_{corr} = .058$ |
| Teenagers vs. Adults | $\chi^2(1,217) = 0.18$, $p_{corr} = .67$ | $\chi^2(1,217) = 0.42$, $p_{corr} = .99$ |

**Table S18. Experiment 2B - Comparison of participants’ Switching Intervals to chance in each age group (non-parametric tests, all participants).** We used Wilcoxon signed-rank tests by group against chance (i.e., the median Switching Interval for simulated chance responses, SI = 6.4). Note that, by design, larger Switching Intervals reflect lower performance. Hence, negative statistics in these tests should be interpreted as evidence for above chance performance. Preschoolers: $N = 128$; School Children: $N = 127$; Preteenagers: $N = 199$; Teenagers: $N = 72$; Adults: $N = 145$. *** : $p < .001$.

| | Preschoolers | School Children | Preteenagers | Teenagers | Adults |
| --- | --- | --- | --- | --- | --- |
| **Switching Intervals vs. chance level** | $V = 1764$<br>$Z = -5.62$, $p < .001$ *** | $V = 0$<br>$Z = -9.78$, $p < .001$ *** | $V = 199$<br>$Z = -11.99$, $p < .001$ *** | $V = 0$<br>$Z = -7.38$, $p < .001$ *** | $V = 0$<br>$Z = -10.46$, $p < .001$ *** |

**Table S19. Experiment 2A - Age group effects on Switching Intervals and Switching Points (parametric tests, outliers excluded).** Analyses were performed using ANOVAs with one between-subject variable for Age group (5 levels: Preschoolers, School Children, Preteenagers, Teenagers, Adults). Estimated marginal means and 95% confidence intervals are reported in the upper part of the table. Significant effects of Age group were explored with pairwise comparisons between groups, adjusted for multiple comparisons using Tukey’s HSD test (lower part of the table). Preschoolers: $N = 45$; School Children: $N = 62$; Preteenagers: $N = 63$; Teenagers: $N = 70$; Adults: $N = 89$. * : $p < .05$; ** : $p < .01$; *** : $p < .001$.

| Age group | Switching Interval | Switching Point |
| --- | --- | --- |
| Preschoolers | 2.1 [1.8, 2.5] | 3.7 [3.4, 4.0] |
| School Children | 1.2 [0.9, 1.5] | 2.9 [2.7, 3.1] |
| Preteenagers | 1.0 [0.7, 1.3] | 3.1 [2.9, 3.3] |
| Teenagers | 0.8 [0.6, 1.1] | 3.6 [3.4, 3.8] |
| Adults | 0.7 [0.5, 1.0] | 3.5 [3.3, 3.7] |
| **Main effect of age group** | $F(4,324) = 13.49$, $p < .001$ ***<br>$\eta^2 = .14$ | $F(4,324) = 9.87$, $p < .001$ ***<br>$\eta^2 = .11$ |
| School Children– Preschoolers | $t(324) = -4.10$, $p_{corr} < .001$ *** | $t(324) = -4.66$, $p_{corr} < .001$ *** |
| Preteenagers – Preschoolers | $t(324) = -5.29$, $p_{corr} < .001$ *** | $t(324) = -3.65$, $p_{corr} = .003$ ** |
| Teenagers– Preschoolers | $t(324) = -6.13$, $p_{corr} < .001$ *** | $t(324) = -0.36$, $p_{corr} = 1.00$ |
| Adults– Preschoolers | $t(324) = -6.85$, $p_{corr} < .001$ *** | $t(324) = -1.35$, $p_{corr} = .66$ |
| Preteenagers – School Children | $t(324) = -1.28$, $p_{corr} = .70$ | $t(324) = 1.12$, $p_{corr} = .80$ |
| Teenagers – School Children | $t(324) = -2.11$, $p_{corr} = .22$ | $t(324) = 4.85$, $p_{corr} < .001$ *** |
| Adults – School Children | $t(324) = -2.72$, $p_{corr} = .053$ | $t(324) = 4.03$, $p_{corr} < .001$ *** |
| Teenagers – Preteenagers | $t(324) = -0.81$, $p_{corr} = .93$ | $t(324) = 3.71$, $p_{corr} = .002$ ** |
| Adults– Preteenagers | $t(324) = -1.34$, $p_{corr} = .66$ | $t(324) = 2.84$, $p_{corr} = .039$ * |
| Adults– Teenagers | $t(324) = -0.51$, $p_{corr} = .99$ | $t(324) = -1.12$, $p_{corr} = .80$ |

**Table S20. Experiment 2A - Comparison of participants’ Switching Intervals to chance in each age group (parametric tests, outliers excluded).** We used Student’s t-tests by group against chance (i.e., the median Switching Interval for simulated chance responses, SI = 6.4). Note that, by design, larger Switching Intervals reflect lower performance. Hence, negative statistics in these tests should be interpreted as evidence for above chance performance. Preschoolers: $N = 45$; School Children: $N = 62$; Preteenagers: $N = 63$; Teenagers: $N = 70$; Adults: $N = 89$. *** : $p < .001$.

| | Preschoolers | School Children | Preteenagers | Teenagers | Adults |
|---|---|---|---|---|---|
| **Switching Intervals vs. chance level** | $t(44) = -19.2$<br>$p < .001$ *** | $t(61) = -30.0$<br>$p < .001$ *** | $t(62) = -38.8$<br>$p < .001$ *** | $t(69) = -48.0$<br>$p < .001$ *** | $t(88) = -62.6$<br>$p < .001$ *** |

**Table S21. Experiment 2B - Age group effects on Switching Intervals and Switching Points (parametric tests, outliers excluded).** Effects of Age group were tested in ANOVAs with one between-subject variable for Age group (five levels: Preschoolers, School Children, Preteenagers, Teenagers, or Adults). Estimated marginal means and 95% confidence intervals are reported in the upper part of the table. Significant effects of Age group were explored with pairwise comparisons between groups, adjusted for multiple comparisons using Tukey’s HSD test (lower part of the table). Preschoolers: $N = 107$; School Children: $N = 127$; Preteenagers: $N = 198$; Teenagers: $N = 72$; Adults: $N = 145$. ** : $p < .01$; *** : $p < .001$.

| Age group | Switching Interval | Switching Point |
| --- | --- | --- |
| Preschoolers | 2.1 [1.9, 2.3] | 3.5 [3.3, 3.6] |
| School Children | 1.4 [1.2, 1.6] | 3.0 [2.9, 3.2] |
| Preteenagers | 1.1 [0.9, 1.2] | 3.4 [3.3, 3.5] |
| Teenagers | 0.7 [0.5, 1.0] | 3.7 [3.5, 3.9] |
| Adults | 0.7 [0.5, 0.8] | 3.7 [3.5, 3.8] |
| **Main effect of age group** | $F(4,644) = 29.16$, $p < .001$ ***<br>$\eta^2 = .15$ | $F(4,644) = 12.00$, $p < .001$ ***<br>$\eta^2 = .07$ |
| School Children– Preschoolers | $t(644) = -4.80$, $p_{corr} < .001$ *** | $t(644) = -4.02$, $p_{corr} < .001$ *** |
| Preteenagers – Preschoolers | $t(644) = -7.50$, $p_{corr} < .001$ *** | $t(644) = -0.70$, $p_{corr} = .96$ |
| Teenagers– Preschoolers | $t(644) = -7.87$, $p_{corr} < .001$ *** | $t(644) = 1.90$, $p_{corr} = .32$ |
| Adults– Preschoolers | $t(644) = -9.92$, $p_{corr} < .001$ *** | $t(644) = 1.68$, $p_{corr} = .44$ |
| Preteenagers – School Children | $t(644) = -2.37$, $p_{corr} = .12$ | $t(644) = 3.91$, $p_{corr} = .001$ ** |
| Teenagers – School Children | $t(644) = -3.86$, $p_{corr} = .001$ ** | $t(644) = 5.54$, $p_{corr} < .001$ *** |
| Adults – School Children | $t(644) = -5.22$, $p_{corr} < .001$ *** | $t(644) = 6.11$, $p_{corr} < .001$ *** |
| Teenagers – Preteenagers | $t(644) = -2.17$, $p_{corr} = .19$ | $t(644) = 2.71$, $p_{corr} = .053$ |
| Adults– Preteenagers | $t(644) = -3.33$, $p_{corr} = .008$ ** | $t(644) = 2.73$, $p_{corr} = .051$ |
| Adults– Teenagers | $t(644) = -0.45$, $p_{corr} = .99$ | $t(644) = -0.52$, $p_{corr} = .99$ |

**Table S22. Experiment 2B - Comparison of participants’ Switching Intervals to chance in each age group (parametric tests, outliers excluded).** We used Student’s t-tests by group against chance (i.e., the median Switching Interval for simulated chance responses, SI = 6.4). Note that, by design, larger Switching Intervals reflect lower performance. Hence, negative statistics in these tests should be interpreted as evidence for above chance performance. Preschoolers: $N = 107$; School Children: $N = 127$; Preteenagers: $N = 198$; Teenagers: $N = 72$; Adults: $N = 145$. *** : $p < .001$.

| | Preschoolers | School Children | Preteenagers | Teenagers | Adults |
|---|---|---|---|---|---|
| **Switching Intervals vs. chance level** | $t(106) = -28.8$<br>$p < .001$ *** | $t(126) = -44.2$<br>$p < .001$ *** | $t(197) = -68.2$<br>$p < .001$ *** | $t(71) = -56.4$<br>$p < .001$ *** | $t(144) = -89.2$<br>$p < .001$ *** |

**A**

| | 0 breakpoint | 1 breakpoint | **2 breakpoints** | 3 breakpoints | 4 breakpoints | 5 breakpoints |
|---|---|---|---|---|---|---|
| **Bayesian Information Criterion (BIC)** | 1955.25 | 1926.46 | **1898.18** | 1913.67 | 1926.92 | 1946.11 |

**B**

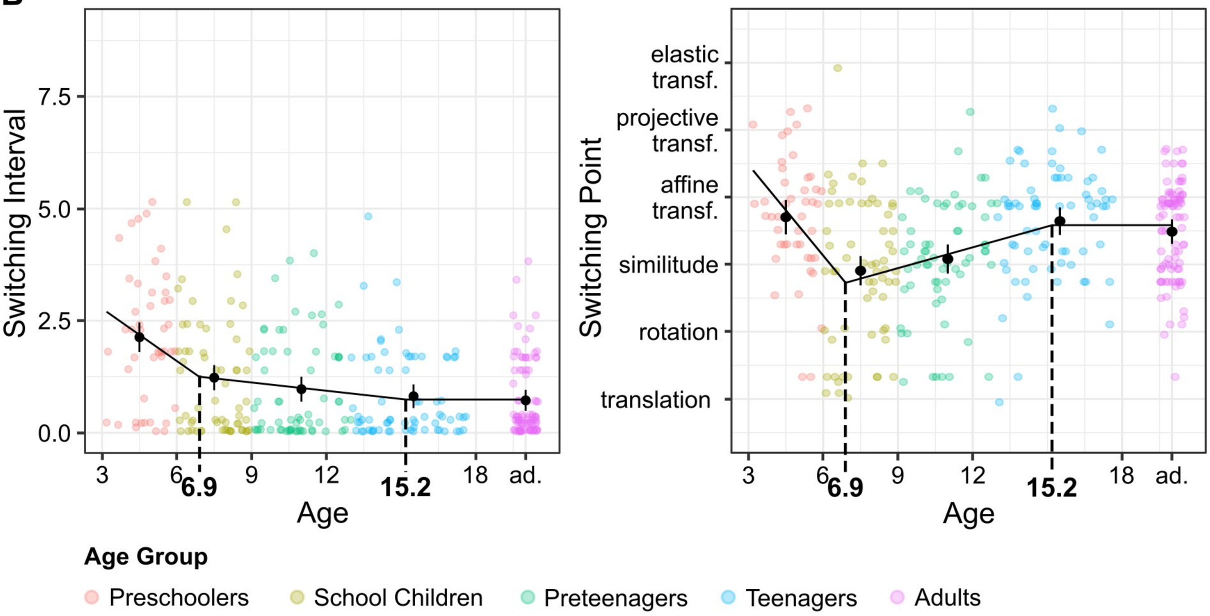



**C**

| | Switching Interval | Switching Point |
|---|---|---|
| Intercept | 3.9 [2.3, 5.7] | 5.8 [4.2, 7.1] |
| Slope 1 | -0.39 [-0.67, -0.13] | -0.45 [-0.71, -0.15] |
| Breakpoint 1 | 6.9 years [6.2, 10.7] | |
| Slope 2 | -0.06 [-0.13, 0.05] | 0.10 [0.07, 0.38] |
| Breakpoint 2 | 15.2 years [11.4, 16.2] | |

**Fig. S1. Experiment 2A - Piecewise linear regression on Switching Intervals and Switching Points.** (A) Bayesian Information Criterion (BIC) for all fitted models - with 0 to 5 breakpoints. The lowest BIC (in bold font) identifies the optimal model (2-breakpoint model). (B) Fit of the 2-breakpoint model (solid line) to participants’ Switching Intervals and Switching Points (Total N = 329; Preschoolers: N = 45; School Children: N = 62; Preteenagers: N = 63; Teenagers: N = 70; Adults: N = 89; Note that outliers were removed in this analysis). Black dots and error bars show estimated marginal means and 95% confidence intervals derived from one-way ANOVAs with one between-participant variable for Age group (5 levels: Preschoolers, School Children, Preteenagers, Teenagers, Adults). Breakpoints are identified by dashed lines and bold labels. (C) 2-breakpoint model parameters (estimates and 95% confidence intervals). Confidence intervals were computed by bootstrap (N = 10,000 samples). By design, our regression estimates common breakpoints for Switching Intervals and Switching Points, and requires the last segment of the fit to be a plateau (slopes = 0).

**A**

| | 0 breakpoint | 1 breakpoint | **2 breakpoints** | 3 breakpoints | 4 breakpoints | 5 breakpoints |
|---|---|---|---|---|---|---|
| **Bayesian Information Criterion (BIC)** | 3802.79 | 3695.39 | **3673.34** | 3686.80 | 3710.40 | 3724.50 |

**B**

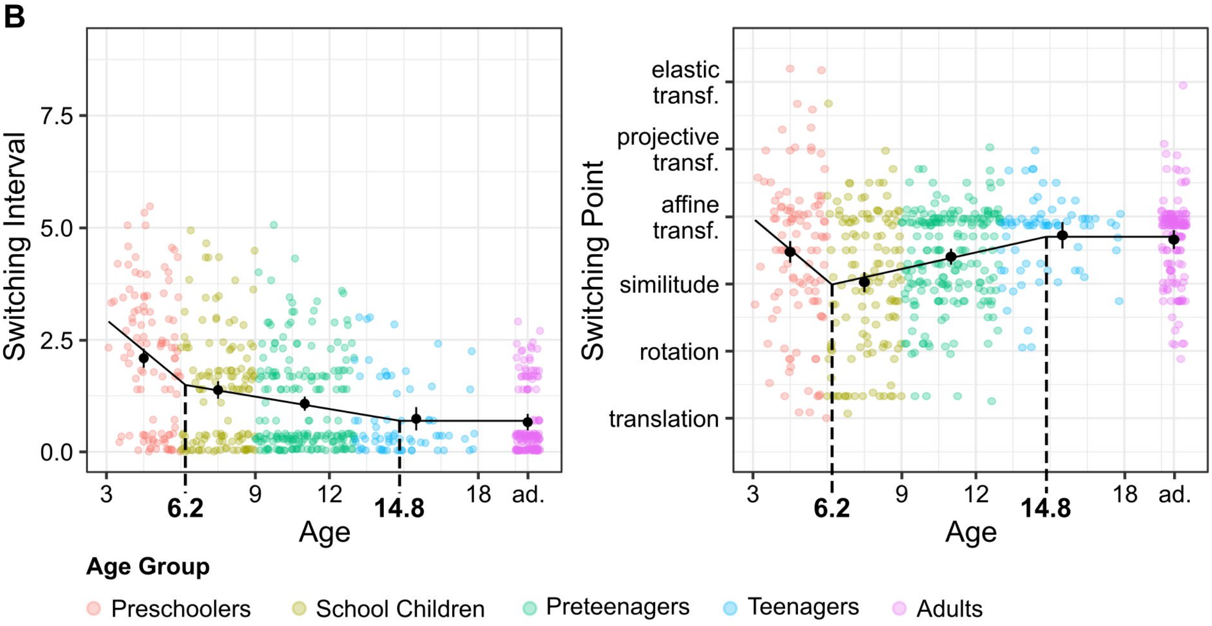


**C**

| | Switching Interval | Switching Point |
|---|---|---|
| Intercept | 4.3 [2.7, 7.9] | 4.9 [3.6, 6.7] |
| Slope 1 | -0.46 [-1.27, -0.16] | -0.31 [-0.73, -0.06] |
| Breakpoint 1 | 6.2 years [4.9, 8.7] | |
| Slope 2 | -0.09 [-0.14, -0.06] | 0.08 [0.05, 0.16] |
| Breakpoint 2 | 14.8 years [12.6, 16.6] | |

**Fig. S2. Experiment 2B - Piecewise linear regression on Switching Intervals and Switching Points.** (A) Bayesian Information Criterion (BIC) for all fitted models - with 0 to 5 breakpoints. The lowest BIC (in bold font) identifies the optimal model (2-breakpoint model). (B) Fit of the 2-breakpoint model (solid line) to participants’ Switching Intervals and Switching Points (Total N = 649; Preschoolers: N = 107; School Children: N = 127; Preteenagers: N = 198; Teenagers: N = 72; Adults: N = 145; Note that outliers were removed in this analysis). Black dots and error bars show estimated marginal means and 95% confidence intervals derived from one-way ANOVAs with one between-participant variable for Age group (5 levels: Preschoolers, School Children, Preteenagers, Teenagers, Adults). Breakpoints are identified by dashed lines and bold labels. (C) 2-breakpoint model parameters (estimates and 95% confidence intervals). Confidence intervals were computed by bootstrap (N = 10,000 samples). By design, our regression estimates common breakpoints for Switching Intervals and Switching Points, and requires the last segment of the fit to be a plateau (slopes = 0).

**A**

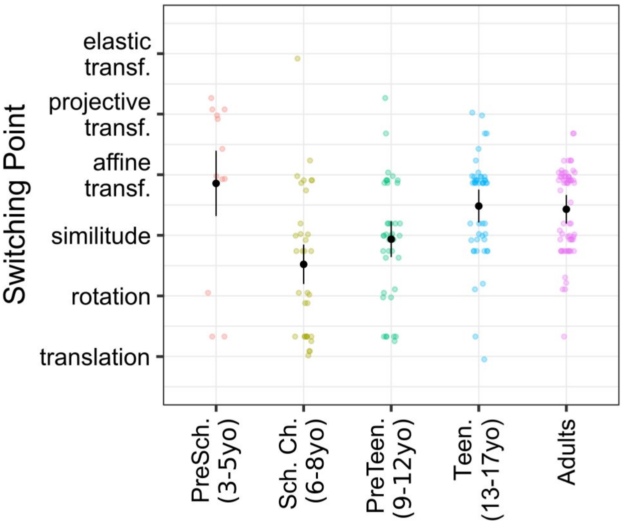


**B**

| Age group | Switching Point |
| --- | --- |
| Preschoolers | 3.9 [3.3, 4.4] |
| School Children | 2.5 [2.2, 2.8] |
| Preteenagers | 2.9 [2.6, 3.2] |
| Teenagers | 3.5 [3.2, 3.8] |
| Adults | 3.4 [3.2, 3.7] |
| **Main effect of age group** | $F(4,190) = 8.42$, $p < .001$ ***<br>$\eta^2 = .15$ |
| School Children– Preschoolers | $t(190) = -4.18$, $p_{corr} < .001$ *** |
| Preteenagers – Preschoolers | $t(190) = -2.95$, $p_{corr} = .029$ * |
| Teenagers– Preschoolers | $t(190) = -1.22$, $p_{corr} = .74$ |
| Adults– Preschoolers | $t(190) = -1.43$, $p_{corr} = .61$ |
| Preteenagers – School Children | $t(190) = 1.86$, $p_{corr} = .34$ |
| Teenagers – School Children | $t(190) = 4.47$, $p_{corr} < .001$ *** |
| Adults – School Children | $t(190) = 4.46$, $p_{corr} < .001$ *** |
| Teenagers – Preteenagers | $t(190) = 2.68$, $p_{corr} = .060$ |
| Adults– Preteenagers | $t(190) = 2.58$, $p_{corr} = .079$ |
| Adults– Teenagers | $t(190) = -0.29$, $p_{corr} = 1.00$ |

**Fig. S3. Experiment 2A - Switching Points of the participants who used fixed response criteria (Switching Interval < 1).** (A) Switching Point by age group (Preschoolers: N = 12; School Children: N = 33; Preteenagers: N = 40; Teenagers: N = 47; Adults: N = 63). Black dots and error bars show estimated marginal means and 95% confidence intervals derived from a one-way ANOVA with one between-participant variable for Age group (5 levels: Preschoolers, School Children, Preteenagers, Teenagers, Adults). (B) Detailed ANOVA results. The upper part of the table reports estimated marginal means and 95% confidence intervals. The significant effect of Age group was explored with pairwise comparisons between groups, adjusted for multiple comparisons using Tukey’s HSD test (lower part of the table).

**A**

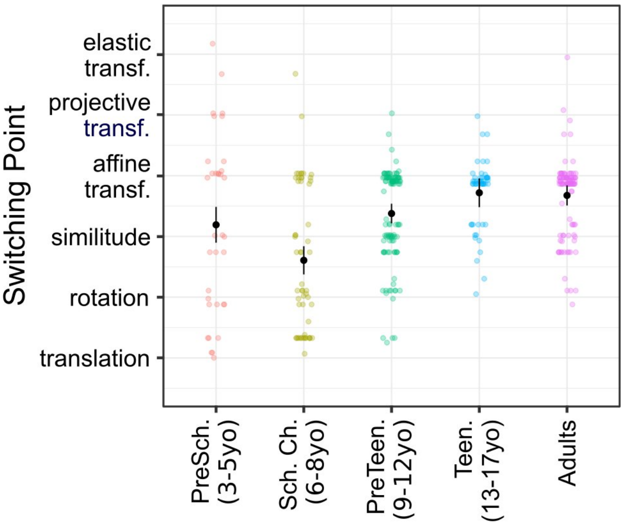


**B**

| Age group | Switching Point |
| --- | --- |
| Preschoolers | 3.2 [2.9, 3.5] |
| School Children | 2.6 [2.4, 2.8] |
| Preteenagers | 3.4 [3.2, 3.5] |
| Teenagers | 3.7 [3.5, 4.0] |
| Adults | 3.7 [3.5, 3.8] |
| **Main effect of age group** | $F(4,357) = 16.19$, $p < .001$ ***<br>$\eta^2 = .15$ |
| School Children– Preschoolers | $t(357) = -3.07$, $p_{corr} = .020$ * |
| Preteenagers – Preschoolers | $t(357) = 1.09$, $p_{corr} = .81$ |
| Teenagers– Preschoolers | $t(357) = 2.75$, $p_{corr} = .050$ * |
| Adults– Preschoolers | $t(357) = 2.81$, $p_{corr} = .042$ * |
| Preteenagers – School Children | $t(357) = 5.36$, $p_{corr} < .001$ *** |
| Teenagers – School Children | $t(357) = 6.61$, $p_{corr} < .001$ *** |
| Adults – School Children | $t(357) = 7.37$, $p_{corr} < .001$ *** |
| Teenagers – Preteenagers | $t(357) = 2.35$, $p_{corr} = .13$ |
| Adults– Preteenagers | $t(357) = 2.53$, $p_{corr} = .087$ |
| Adults– Teenagers | $t(357) = -0.30$, $p_{corr} = 1.00$ |

**Fig. S4. Experiment 2B - Switching points of the participants who used fixed response criteria (Switching Interval < 1).** (A) Switching Point by age group (Preschoolers: N = 34; School Children: N = 55; Preteenagers: N = 113; Teenagers: N = 53; Adults: N = 107). Black dots and error bars show estimated marginal means and 95% confidence intervals derived from a one-way ANOVA with one between-participant variable for Age group (5 levels: Preschoolers, School Children, Preteenagers, Teenagers, Adults). (B) Detailed ANOVA results. The upper part of the table reports estimated marginal means and 95% confidence intervals. The significant effect of Age group was explored with pairwise comparisons between groups, adjusted for multiple comparisons using Tukey’s HSD test (lower part of the table).

**Table S23. Experiments 2A and 2B - Three-way ANOVA on participants’ responses.** We conducted an ANOVA on the differences in percentages of participants’ “different” responses between adjacent transformations, which estimates the percentage of participants’ responses aligned with each geometry. The ANOVA had two between-participant variables for Age group (five levels: Preschoolers, School Children, Preteenagers, Teenagers, Adults) and Experiment (two levels: Experiment 2A, Experiment 2B), and one within-participant variable for Geometry (five levels: Identity, Scaled Euclidean, Unscaled Euclidean, Affine, Projective). Statistics related to the variable Geometry are corrected for non-sphericity with Greenhouse-Geisser’s method. We explored significant interactions involving the variable Experiment by computing simple contrasts across experiments 2A and 2B for each variable identified in the interactions, with $p$-values adjusted using Holm’s method.

* : $p < .05$; ** : $p < .01$; *** : $p < .001$.

| | | |
|---|---|---|
| **Main effects** | | |
| Experiment | | $F(1,1007) = 0.94$, $p = .33$<br>$\eta^2 < .01$ |
| Age Group | | $F(4,1007) = 36.39$, $p < .001$ ***<br>$\eta^2 = .13$ |
| Geometry | | $F(3.2,3182.2) = 129.90$, $p < .001$ ***<br>$\eta^2 = .11$ |
| **Interactions** | | |
| Experiment:Age Group | | $F(4,1007) = 0.33$, $p = .86$<br>$\eta^2 < .01$ |
| Experiment:Geometry | | $F(3.2,3182.2) = 4.06$, $p = .006$ **<br>$\eta^2 < .01$ |
| *Identity geometry, Exp2A - Exp2B* | | $t(1007) = 0.85$, $p_{corr} = .96$ |
| *Scaled Euclidean geometry, Exp2A - Exp2B* | | $t(1007) = 2.20$, $p_{corr} = .11$ |
| *Unscaled Euclidean geometry, Exp2A - Exp2B* | | $t(1007) = -2.85$, $p_{corr} = .023$ * |
| *Affine geometry, Exp2A - Exp2B* | | $t(1007) = -0.99$, $p_{corr} = .96$ |
| *Projective geometry, Exp2A - Exp2B* | | $t(1007) = 0.48$, $p_{corr} = .96$ |
| Age Group:Geometry | | $F(12.6,3182.2) = 14.23$, $p < .001$ ***<br>$\eta^2 = .05$ |
| Experiment:Age Group:Geometry | | $F(12.6,3182.2) = 1.80$, $p = .040$ *<br>$\eta^2 = .01$ |
| *Identity geometry* | | |
| | *Preschoolers, Exp2A - Exp2B* | $t(1007) = -0.65$, $p_{corr} = 1.00$ |
| | *School Children, Exp2A - Exp2B* | $t(1007) = -0.09$, $p_{corr} = 1.00$ |
| | *Preteenagers, Exp2A - Exp2B* | $t(1007) = 2.70$, $p_{corr} = .16$ |
| | *Teenagers, Exp2A - Exp2B* | $t(1007) = 0.02$, $p_{corr} = 1.00$ |
| | *Adults, Exp2A - Exp2B* | $t(1007) = 0.08$, $p_{corr} = 1.00$ |
| *Scaled Euclidean geometry* | | |
| | *Preschoolers, Exp2A - Exp2B* | $t(1007) = 0.16$, $p_{corr} = 1.00$ |
| | *School Children, Exp2A - Exp2B* | $t(1007) = 0.58$, $p_{corr} = 1.00$ |
| | *Preteenagers, Exp2A - Exp2B* | $t(1007) = 0.14$, $p_{corr} = 1.00$ |

| | | |
|---|---|---|
| | *Teenagers, Exp2A - Exp2B* | $t(1007) = 1.61, p_{corr} = 1.00$ |
| | *Adults, Exp2A - Exp2B* | $t(1007) = 2.54, p_{corr} = .24$ |
| *Unscaled Euclidean geometry* | | |
| | *Preschoolers, Exp2A - Exp2B* | $t(1007) = -0.52, p_{corr} = 1.00$ |
| | *School Children, Exp2A - Exp2B* | $t(1007) = 0.12, p_{corr} = 1.00$ |
| | *Preteenagers, Exp2A - Exp2B* | $t(1007) = -0.06, p_{corr} = 1.00$ |
| | *Teenagers, Exp2A - Exp2B* | $t(1007) = -2.56, p_{corr} = .24$ |
| | *Adults, Exp2A - Exp2B* | $t(1007) = -3.46, p_{corr} = .014$ * |
| *Affine geometry* | | |
| | *Preschoolers, Exp2A - Exp2B* | $t(1007) = 0.64, p_{corr} = 1.00$ |
| | *School Children, Exp2A - Exp2B* | $t(1007) = -1.30, p_{corr} = 1.00$ |
| | *Preteenagers, Exp2A - Exp2B* | $t(1007) = -2.84, p_{corr} = .11$ |
| | *Teenagers, Exp2A - Exp2B* | $t(1007) = 0.28, p_{corr} = 1.00$ |
| | *Adults, Exp2A - Exp2B* | $t(1007) = 0.91, p_{corr} = 1.00$ |
| *Projective geometry* | | |
| | *Preschoolers, Exp2A - Exp2B* | $t(1007) = 0.92, p_{corr} = 1.00$ |
| | *School Children, Exp2A - Exp2B* | $t(1007) = -0.35, p_{corr} = 1.00$ |
| | *Preteenagers, Exp2A - Exp2B* | $t(1007) = -0.04, p_{corr} = 1.00$ |
| | *Teenagers, Exp2A - Exp2B* | $t(1007) = 0.60, p_{corr} = 1.00$ |
| | *Adults, Exp2A - Exp2B* | $t(1007) = -0.17, p_{corr} = 1.00$ |

**Table S24. Experiments 2A and 2B - Scheirer-Ray-Hare test on participants’ Switching Intervals and Switching Points (all participants).** We conducted Scheirer-Ray-Hare tests separately on Switching Intervals and Switching Points, with two between-participant variables for Age group (five levels: Preschoolers, School Children, Preteenagers, Teenagers, Adults) and Experiment (two levels: Experiment 2A, Experiment 2B). The interactions between Age Group and Experiment were not significant, hence were not explored any further.

| | Switching Interval | Switching Point |
| --- | --- | --- |
| **Main effects** | | |
| Experiment | $H(1) = 0.04$, $p = .84$ | $H(1) = 4.07$, $p = .044$ * |
| Age Group | $H(4) = 150.71$, $p < .001$ *** | $H(4) = 56.32$, $p < .001$ *** |
| **Interaction** | | |
| Experiment:Age Group | $H(4) = 2.18$, $p = .70$ | $H(4) = 4.86$, $p = .30$ |

**Table S25. Experiments 2A and 2B - Two-way ANOVA on participants’ Switching Intervals and Switching Points (outliers excluded).** We conducted an ANOVA with two between-participant variables for Age group (five levels: Preschoolers, School Children, Preteenagers, Teenagers, Adults) and Experiment (two levels: Experiment 2A, Experiment 2B). The interaction between Age group and Experiment was not significant, hence it was not explored any further.

| | **Switching Interval** | **Switching Point** |
| --- | --- | --- |
| **Main effects** | | |
| Experiment | $F(1,969) = 0.00$, $p = .98$<br>$\eta^2 < .01$ | $F(1,969) = 2.43$, $p = .12$<br>$\eta^2 < .01$ |
| Age Group | $F(4,969) = 39.24$, $p < .001$ ***<br>$\eta^2 = .14$ | $F(4,969) = 19.77$, $p < .001$ ***<br>$\eta^2 = .08$ |
| **Interaction** | | |
| Experiment:Age Group | $F(4,969) = 0.46$, $p = .77$<br>$\eta^2 < .01$ | $F(4,969) = 1.93$, $p = .10$<br>$\eta^2 = .01$ |
